# A limited proteolysis pipeline for target deconvolution enables intelligent data acquisition strategies and reveals dynamics of protein complex architecture

**DOI:** 10.64898/2026.12.07.771435

**Authors:** Alex J. Bott, Christopher D. McGann, Emmanuella Owolabi, Joao A. Paulo, Edward L. Huttlin, Steven P. Gygi, Jonathan G. Van Vranken

## Abstract

Limited proteolysis coupled to mass spectrometry maps protein-ligand interactions across native proteomes with site-level resolution, but peptide-centric readouts demand accurate and complete peptide quantification. Here we describe SL-TMT-PELSA, a plate-based, isobaric-labeling implementation of the peptide-centric local stability assay (PELSA) that quantifies more than 100,000 peptides per experiment with no missing values. Applied to nine compounds, SL-TMT-PELSA localized binding sites, uncovered off-targets including CAMKK2, which we validated in cells, and assigned apparent binding affinities consistent with published values. Because target engagement is read out by a small number of responsive peptides, we developed targetDig, which pairs a discovery experiment with real-time targeted acquisition of reporter peptides to generate binding curves from an unfractionated run with improved curve quality. Finally, peptides altered on non-kinase subunits of kinase complexes, including PIK3R2/p85β, localized to predicted interfaces with their kinase partners, capturing inhibitor-induced changes in complex architecture.

## Introduction

The ability to define compound target engagement is central to our understanding of protein function and drug mechanism of action. Mass spectrometry (MS)-based proteomics has emerged as a powerful, unbiased platform that supports the simultaneous quantification of thousands of proteins thereby providing access to the full range of targets that dictate compound activity. While early efforts to define target engagement on a proteome-wide scale depended on chemical derivatization of the ligand,^1^ recent work has increasingly favored modification-free strategies that probe compound binding in native systems. These modification-free methods tend to probe changes in conformational stability as a proxy for ligand-binding. Among these, thermal shift assays and limited proteolysis have become the most widely adopted and infer target engagement by assessing alterations in compound-dependent thermal denaturation and protease accessibility, respectively.^2–4^ Starting from the ground-breaking descriptions of thermal proteome profiling and LiP-MS, the field has continued to optimize these approaches to improve sensitivity, proteomic coverage, quantitative accuracy, and throughput, which has resulted in a diverse and complementary tool kit for assessing protein-ligand interactions on a proteome-wide scale.^5–8^

For decades, limited proteolysis has served as a foundational tool for interrogating protein conformational changes. Classically, a folded protein is subjected to a brief pulse with a broad-spectrum protease—typically proteinase K—which cleaves at flexible, solvent-exposed, or otherwise unstructured regions while leaving more tightly folded segments intact. The resulting fragmentation pattern therefore encodes a unique structural signature that is sensitive to exogenous perturbations of conformation or stability such as ligand binding, which can be read out as a change in protease accessibility. Coupling this readout to MS-based proteomics (LiP-MS) transformed this assay and enabled protease accessibility to be mapped across thousands of proteins in parallel thereby supporting the unbiased assessment of ligand binding across a complex native proteome.^3^ The peptide-centric local stability assay (PELSA) is a recent iteration of this concept that departs from the conventional two-enzyme workflow, in which a limited pulse of a nonspecific protease is followed by complete tryptic digestion.^9–11^ Instead, PELSA applies a large excess of trypsin directly to native proteins in a single disruptive trypsinization step, a change that amplifies the readout of ligand-induced local stability shifts.

Importantly, PELSA can achieve all the major benchmarks of previous stability-based approaches. Through careful interpretation of proteolytic cleavage patterns, it can assign protein-ligand interactions with site-specific resolution.^7,12^ Furthermore, the assay is sufficiently sensitive and dose responsive as to support the generation of complete binding curves and assignments of binding affinity. Because the assay reads out ligand binding at the level of individual peptides, its performance is tied directly to the accuracy and depth of peptide-level quantitation and, up until this point, has mostly relied on data-independent acquisition (DIA) to make these measurements.^13,14^ This quantitative foundation has been especially valuable for scaling PELSA to larger numbers of samples, and it has supported the development of higher-throughput implementations capable of profiling ligand engagement across many conditions or concentrations in a single study.^10,12,15^ Furthermore, while TMT-based quantitation has been applied to PELSA-like workflows, the current iteration does not support higher-throughput, plate-based experiments that are accessible to DIA-based workflows.^11^

DIA reconstructs peptide-level comparisons from independently acquired runs,^14,16^ which increases the potential of data incompleteness and other quantitative artifacts. Tandem mass tag (TMT)-based sample multiplexing, on the other hand, encodes peptides from multiple samples with isobaric tags such that each peptide can be quantified from the same spectra.^17,18^ As such, it is purpose-built for the relative peptide-level quantitative comparisons required for high-quality PELSA data. To assess the value of TMT-based quantification in the context of higher throughput PELSA applications, we developed a TMT-based PELSA workflow, which we term streamlined-TMT-PELSA (SL-TMT-PELSA).^19^ Of note, the workflow is high-throughput and best performed on a 96-well plate scale. Furthermore, this design largely eliminates the missing values that accumulate across separate DIA acquisitions, yielding complete quantitative matrices in which every peptide is measured in every sample of a set. Finally, when coupled with offline fractionation and high-field asymmetric waveform ion mobility spectrometry (FAIMS),^20^ SL-TMT-PELSA delivers highly accurate peptide-level quantification while reaching a depth of proteome coverage on par with established DIA-based workflows.^16,21^ Applying this strategy to a small collection of drugs, we show that TMT-based PELSA reproduces the full range of measurements accessible to DIA workflows, and, further, that it opens the door to intelligent data acquisition strategies that enable the targeted quantification of high-value PELSA peptides.

## Results

### Establishing a streamlined TMT-based PELSA workflow

To investigate the utility of our plate-based SL-TMT-PELSA workflow, we selected nine compounds with well-defined targets and mechanisms of action. This included six ATP-competitive kinase inhibitors (OTS167, Ralimetinib, OTS514, BI 2536, AZD-5438, and Pictilisib), two allosteric kinase inhibitors (Necrostatin-2 and MK-2206), and one lysine demethylase inhibitor (GSK-LSD1).^22–30^ To begin, we arrayed compounds and DMSO across a 96-well plate such that each pair of columns would constitute a single TMTpro 16-plex experiment comprising four replicates each of three treatment doses (100 nM, 1 µM, and 10 µM) and a vehicle control (Figure 1A). In total, we planned to generate ten TMTpro 16-plex experiments across two 96-well plates, with OTS167 being assayed on both plates. Each well of the 96-well plate was then loaded with native K562 lysate (100 µL at 1 mg/mL) and incubated at room temperature for twenty minutes. Each treated proteome (50 µg) was then transferred to a fresh 96-well plate that was pre-loaded with 25 µg of trypsin. After a 4-minute incubation at room temperature, the reactions were quenched with 8 M guanidinium-HCl (final concentration 6 M). Each well was desalted and the purified peptides were solubilized and labeled with TMTpro reagents. Labeled peptides were pooled and fractionated by basic reversed-phase high-performance liquid chromatography (24 fractions). Finally, twelve to twenty-four offline fractions per plex were quantified by LC-MS/MS on a Thermo Fisher Orbitrap Eclipse or Orbitrap Astral mass spectrometer (Figure 1A and S1).

**Figure 1.**
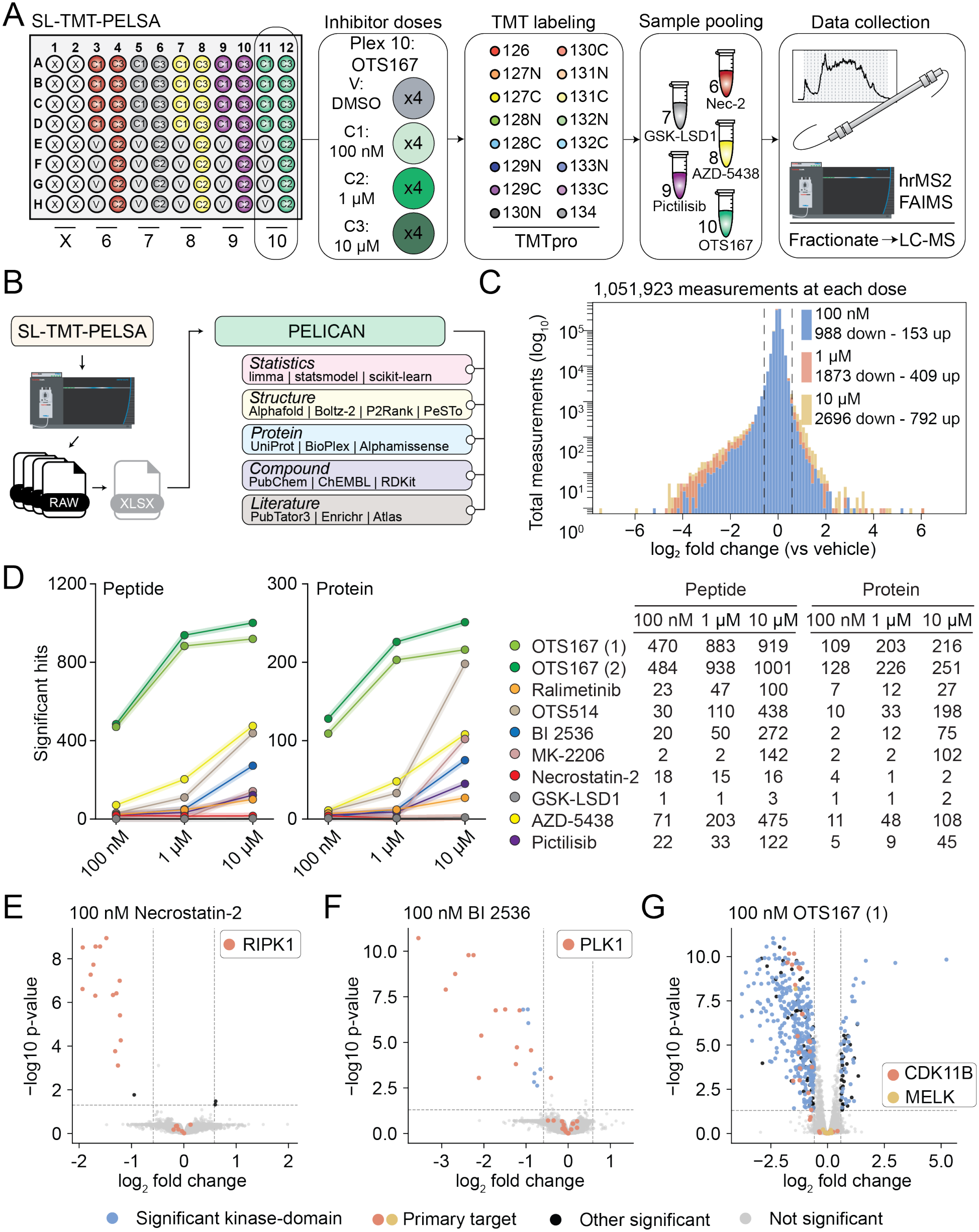
*A high-throughput TMT-based PELSA pipeline for drug-target deconvolution.* A. Schematic of SL-TMT-PELSA. Native lysates were treated with 9 compounds across two 96-well plates. OTS167 was assayed on each 96-well plate for a total of 10 treatment groups. Each compound was assayed at three concentrations with 4 replicates generating a total of 16 samples that were labeled with TMTpro reagents. After sample pooling, each 16-plex was fractionated and analyzed by mass spectrometry. B. Overview of PELICAN. Database search results were processed through PELICAN with limma for differential accessibility. Proteome-wide scores (PeSTo and P2Rank) were pre-computed and protein-ligand pairs were co-folded with Boltz-2. Ligands were queried by matching SMILES and InChIKey. Peptides were mapped by accession and sequence identity for integration with annotation layers. C. Distribution of peptide-level log_2_ fold change measurements (compound/DMSO) at each inhibitor concentration (3,155,769 total measurements). The dashed lines represent the log2 fold change cutoff for hit-calling (±0.585; 1.5-fold). Peptide count is represented on a log_10_ scale. D. Total significant peptide-level (left, top and bottom panels) and protein-level (right, top and bottom panels) hits upon treatment with each inhibitor at each dose. Peptide-level hits are defined as having an adjusted p-value ≤ 0.05 and an absolute log2 fold change ≥ 0.585 (1.5-fold). Protein-level hits are defined as having at least one significantly altered peptide. E-G. Volcano plots representing the significantly altered peptides after treatment with 100 nM Necrostatin-2 (E), BI 2536 (F), and OTS167 (G), respectively. Peptides corresponding to the primary target of each compound are represented by orange or gold points. Significantly altered peptides that map to protein kinase domains are represented by blue points. All other significant peptides are represented by black points.

To complement our benchtop workflow, we developed PELICAN (**P**ELSA-**E**nhanced **L**igand **I**nteraction **C**apture and **An**alysis), which enables data analysis and visualization (Figure 1B). After database searching, each peptide is collapsed to a single measurement by summing TMT signal across its peptide spectral matches (PSMs), and differential stability is tested with limma for each dose against vehicle.^31^ PELICAN reads these results and calls a peptide a hit at a Benjamini-Hochberg^32^ adjusted p ≤ 0.05 and a fold change of at least 1.5 (|log_2_ fold change| ≥ 0.585; adjustable). The Experiment tab summarizes each dataset: peptide- and protein-level hit counts, the overlap of hits across doses, sample PCA, and enrichment against external gene-set libraries (Enrichr) and against other PELSA datasets.^33–35^ The Protein tab links a peptide table, a volcano plot, a domain plot and the protein’s structure (Mol*): selecting a peptide in any view highlights it in all the others.^36^ Structures come from the AlphaFold Database^37^ on demand, annotated with UniProt features and binding sites,^38^ AlphaMissense pathogenicity,^39^ and precomputed proteome-wide P2Rank^40^ pocket predictions and PeSTo^41^ binding-interface scores. PELICAN also reads Boltz-2^42^ predictions, protein–ligand co-folds and apo folds, with per-model confidence (ligand ipTM, pose agreement, ligand ipSAE^43^) and ligand contact residues. A Ligand tab uses each compound’s SMILES and PDB chemical component code to show computed descriptors (RDKit), PubChem properties,^44^ PDB structures containing the ligand, and known targets from ChEMBL and PubChem.^45^ An atlas across all datasets supports comparison between experiments and the history of individual peptides, and a literature search built on PubTator3^46^ finds publications co-mentioning the ligand and each hit protein. Together, the combination of SL-TMT-PELSA and PELICAN represents a comprehensive platform for mapping protein-ligand interactions on a proteome-wide scale.

After collecting each of the ten datasets, we quantified an average of 105,192 unique peptides with no missing values (< 300 PSMs contained a zero in one channel), which mapped to nearly 8,000 proteins per multiplexed analysis (Figure S2A-B). The total number of quantified peptides depended on the length of gradients, the total number of offline fractions that were acquired, and the instrument model. Frequently, we recorded multiple PSMs per peptide, which were summed for the final peptide-level value (Figure S2C). This ultimately helped improve quantitative precision, resulting in a median %CV less than 10% across all replicate groups (Figure S2D). Using PELICAN, we reported a total of 1,051,923 peptide measurements (log2 fold change with respect to the DMSO control) per dose with a clear dose-dependent increase in the total number of differentially abundant peptides (adjusted p-value ≤ 0.05, |log2 fold change| ≥ 0.585; Figure 1C-D). In general, it was more common for a significantly differential peptide to experience a decrease in abundance; however, a large number of peptides were also observed to increase in abundance after compound treatment (Figure 1C). Each of the nine compounds presented unique PELSA signatures. At the lowest dose (100 nM), the total number of significantly differential peptides varied from just one peptide (one protein) to nearly 500 (more than 100 proteins), which speaks to the diversity of specificity across the selected set of inhibitors (Figure 1D). Treatment with 100 nM Necrostatin-2, an allosteric RIPK1 inhibitor, for example, produced a total of 18 significant peptide hits, 15 of which mapped to its primary target (Figure 1E). Likewise, BI 2536 was quite specific for its primary target but also appeared to engage one additional kinase (CAMKK2) at the lowest dose, with other kinases and bromodomain proteins emerging as hits at the 1 µM dose (Figure 1F). Finally, OTS167 was the most promiscuous compound, which appeared to engage more than 100 proteins at its lowest treatment concentration including two well-validated targets—CDK11B and MELK—and a host of other kinases (Figure 1G).

OTS167 was assayed on each of the two 96-well plates and was used to assess cross-plate variability and judge the robustness of the workflow. One dataset was collected on an Orbitrap Eclipse Tribrid and the other on an Orbitrap Astral. As expected, the depth of coverage on the Astral exceeded the Eclipse, even with a fraction of the total analysis time (Figure S2A). While there was significant overlap in the total number of quantified peptides (74,839), there was a large population of peptides that were quantified exclusively in one dataset or the other (Figure S3A). The overlap of total quantified proteins was much greater with peptides from the same 7,468 proteins being quantified in each run (Figure S3B). Although the correlation between log_2_ fold change measurements was weak across the entirety of the data, peptides that passed as significant in each dataset had a high correlation further supporting the accuracy of TMT-based quantitation (Figure S3C-E). Finally, of the nearly 75,000 peptides that were quantified in both datasets, there was a strong overlap of significant peptide hits; however, there were still examples of proteins that were hits in only one dataset (Figure S3F-J). This was usually the result of stochastic peptide selection during data-dependent acquisition (Figure S3I-J). For instance, there were two peptide hits for CDK16 in the Eclipse run, while neither of these peptides were detected on the Astral and no differential CDK16 peptides were found (Figure S3I).

### A comprehensive comparison of PELSA and PISA in the context of drug-target deconvolution

Building on our previous experience with proteome integral solubility alteration (PISA),^47,48^ we sought to compare the PISA and PELSA profiles of each of the nine compounds across each of the three doses (Figure 2A). While both methods read out ligand-induced changes in protein stability, they do so at different levels of resolution. PELSA relies on peptide-level quantitation. Therefore, quantifying a peptide (or peptides) from a bona fide target does not guarantee that it will be called a hit. Instead, the quantified peptide must localize to a region whose protease susceptibility changes in response to ligand binding, typically at or near the binding site. PISA, instead, relies on protein-level quantitation, which integrates the change in solubility across the whole protein. Thus, one or two quantified peptides are often enough to call a hit, regardless of their position in the protein. PELSA datasets consistently quantified peptides from more proteins and kinases than PISA (Figure 2B-C). Despite these overall differences in coverage, the total number of significant target identifications scaled somewhat linearly across each method (Figure 2D and S4A-L). For these comparisons, we leaned on 1 µM treatments in PELSA and 10 µM treatments in PISA, which are the doses we believe will capture most high-confidence targets without accumulating significant non-specific (false positive) hits. As such, a compound with few hits by PELSA tended to have few hits by PISA and vice versa.

**Figure 2.**
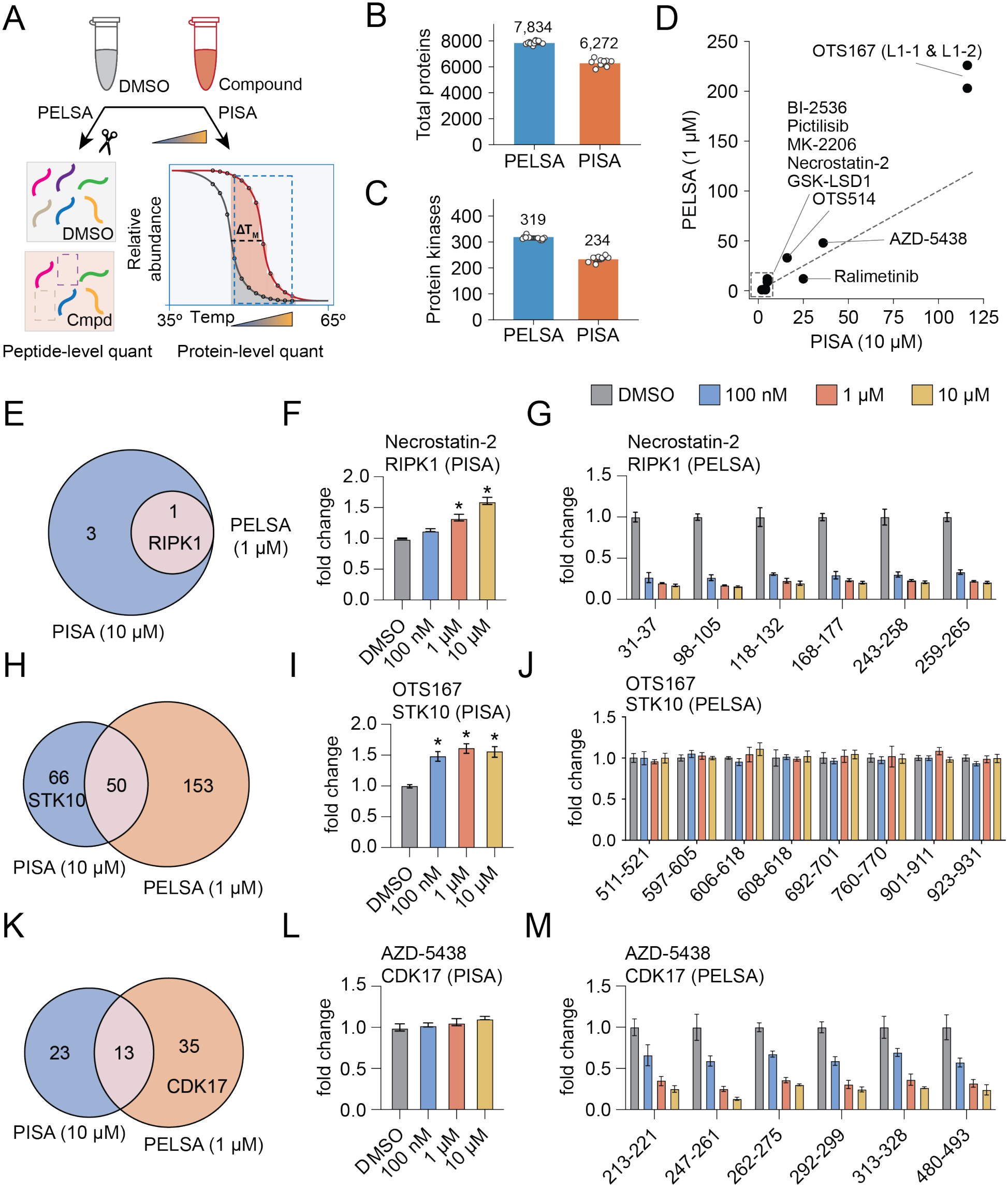
*A comprehensive comparison of PELSA and PISA in the context of drug-target deconvolution.* A. Native lysates were treated with each compound at 100 nM 1 µM, and 10 µM and analyzed by PELSA or PISA. B-C. Total proteins (B) and kinases (C) quantified by PELSA (blue) or PISA (orange). The count from each dataset is represented by a white point. A protein was counted as one distinct UniProtKB accession after collapsing alternative isoform accessions to their canonical entry Kinases include all reviewed human UniProt entries with protein kinase activity (GO:0004672).^38^ D. Scatter plots of total protein-level hits as determined by PELSA (1 µM; y-axis) vs. PISA (10 µM; x-axis). For PELSA, protein-level hits are defined as having at least one significantly altered peptide. E-G. Native lysates were treated with 100 nM, 1 µM, or 10 µM Necrostatin-2 and analyzed by PELSA or PISA. Venn diagram comparing the Necrostatin-2 hits as determined by PELSA (1 µM) or PISA (10 µM; E). PISA fold change measurements for RIPK1 at each dose (F). PELSA fold change for a subset of RIPK1 peptides (kinase domain-localized) at each dose (G). H-J. Native lysates were treated with 100 nM, 1 µM, or 10 µM OTS167 and analyzed by PELSA or PISA. Venn diagram comparing the OTS167 hits as determined by PELSA (1 µM) or PISA (10 µM; H). PISA fold change measurements for STK10 at each dose (I). PELSA fold change for a subset of STK10 peptides at each dose (J). K-M. Native lysates were treated with 100 nM, 1 µM, or 10 µM AZD-5438 and analyzed by PELSA or PISA. Venn diagram comparing the AZD-5438 hits as determined by PELSA (1 µM) or PISA (10 µM; K). PISA fold change measurements for CDK17 at each dose (L). PELSA fold change for a subset of CDK17 peptides (kinase domain-localized) at each dose (M).

Upon comparing the two methods, we could document an abundance of overlap with respect to each set of called targets. For example, RIPK1 passed as a dose-dependent hit in both methods (Figure 2E-G and S4G-H). While there was significant overlap in the protein targets that were identified by each approach, there were still examples in which a putative target was found by one method but not the other (Figure 2E-M and S4G-L). STK10 was a putative OTS167 hit by PISA but not PELSA, while CDK17 was a potential AZD-5438 target by PELSA but not PISA (Figure 2H-M and S4I-L). Thus, it appears that PISA and PELSA represent complementary tools for assessing target engagement across native proteomes that can deliver a more complete roster of putative targets than either approach can independently.

### Using SL-TMT-PELSA to localize the site of compound binding

While PISA and PELSA each represent valuable tools for identifying the protein targets of small molecule drugs, the ability to assess target engagement with site-specific resolution is a major advantage of PELSA and other limited proteolysis approaches.^3,9,10^ Because most of the compounds we screened targeted protein kinases, we expected that there would be a significant enrichment of kinase domain-localized peptides amongst the significant hits for most of the compounds. Indeed, six of the eight kinase inhibitors showed a significant enrichment of kinase domain-localized peptides among their significant hits at all doses (Figure 3A-C). Pictilisib, an ATP-competitive phosphoinositide 3-kinase (PI3K) inhibitor, showed clear evidence of engagement of its primary targets down to the lowest dose, but failed to show an enrichment of kinase domain-localized peptides.^27^ Only at the highest concentration did we observe an enrichment in kinase domain-localized peptides due to the accumulation of off-target engagement of other kinases (Figure 3A-C). Despite being an allosteric inhibitor, Necrostatin-2 still enriched for kinase domain-localized peptides, as its allosteric binding site is localized to the protein kinase domain of RIPK1.^49^ This is not the case for MK-2206, the allosteric AKT inhibitor, which engages an allosteric site distinct from its protein kinase domain.^50^ Finally, GSK-LSD1, which exclusively engaged its primary target, KDM1A, showed no enrichment of kinase domain-localized peptides at any dose, as expected (Figure 3A-C).

**Figure 3.**
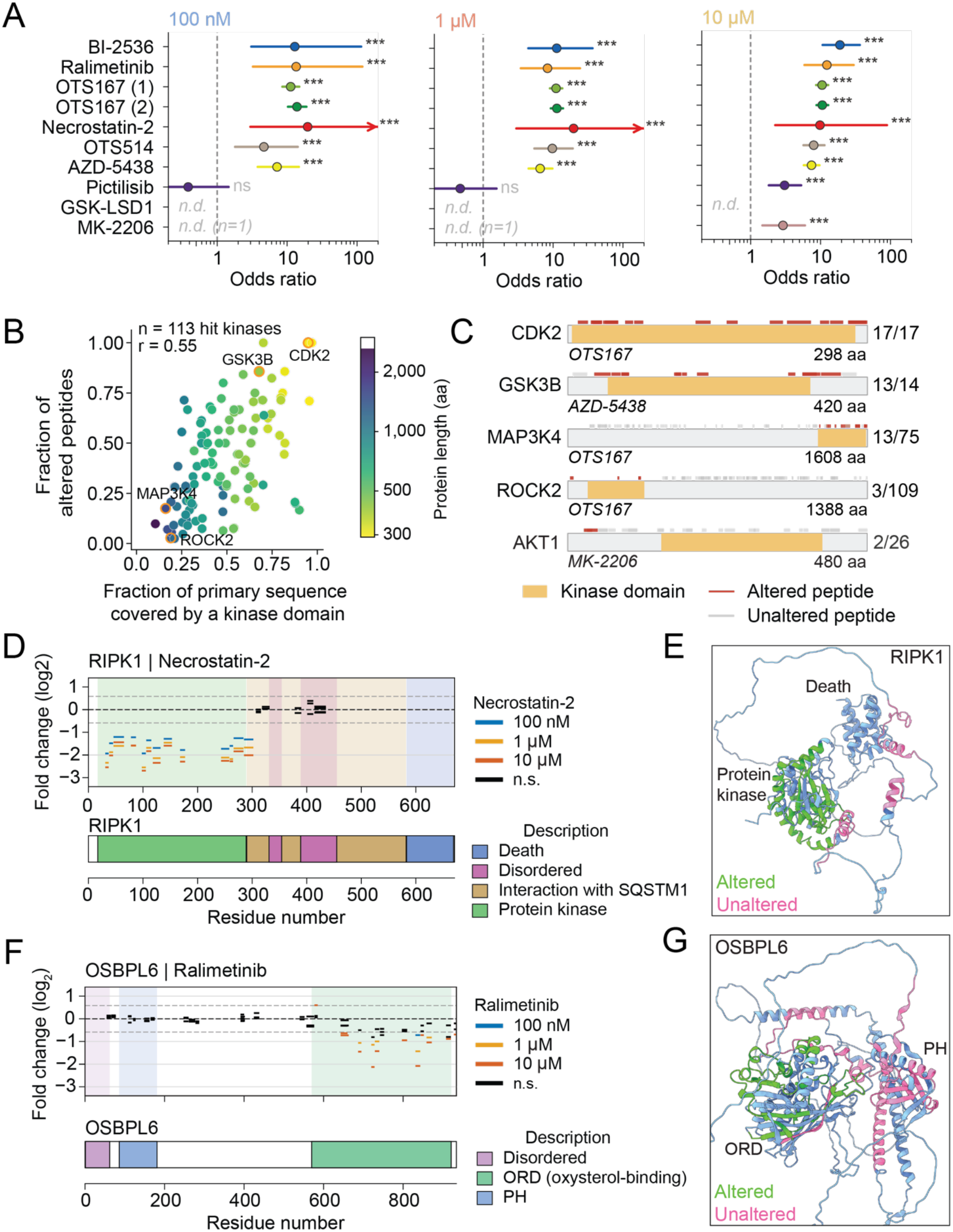
*Using SL-TMT-PELSA to localize the site of compound binding.*A. Forest plots of kinase-domain enrichment for each PELSA dataset at 100 nM (left panel), 1 µM (middle panel), and 10 µM (right panel). For each dataset and dose, peptides belonging to human protein kinases (reviewed human UniProt entries; GO:0004672; N = 330) were classified by whether they were significantly altered (adjusted p-value ≤ 0.05 and |log*₂* fold change| ≥ 0.585) and whether they fall within the UniProt-annotated kinase domain. Points represent the odds ratio for enrichment of altered peptides inside the kinase domain. Horizontal bars represent the 95% confidence interval (conditional maximum-likelihood odds ratio; one-sided Fisher’s exact test). Arrowheads denote confidence intervals extending beyond the plotted range (odds-ratio axis capped at 200). The dashed vertical line at odds ratio = 1 marks no enrichment. Points to the right of this line indicate preferential engagement of the kinase domain. Significance was determined using a one-sided Fisher exact test for enrichment, Benjamini–Hochberg corrected within each dose across the nine datasets with a defined p-value: * q < 0.05, ** q < 0.01, *** q< 0.001; ns, not significant; n.d., not determined (no significantly altered kinase-domain–eligible peptides). B. One point per kinase (n = 113). A kinase enters the panel if at least two of its peptides are altered in at least one dataset and is plotted at its strongest response across the ten datasets. The x-axis is the fraction of the protein occupied by its catalytic (kinase) domain — UniProt "Protein kinase" domain length (or "PI3K/PI4K catalytic" for PI3K-family kinases) divided by total protein length. The y-axis is the fraction of that protein’s quantified peptides scored as differentially abundant at 100 nM and/or 1 µM. Points are colored by protein length. Points with orange edges highlight the proteins displayed in panel C. C. Linear domain maps of CDK2, GSK3B, MAP3K4, ROCK2, and AKT1. Kinase domains are indicated by gold boxes. Red lines indicate the position of a significantly altered peptide. Gray lines represent the position of other quantified peptides. D. Linear model of RIPK1. Each line in the upper panel represents the position of a quantified peptide in the context of the primary sequence (x-axis). The position of each line on the y-axis denotes its log_2_ fold change after treatment with each dose of Necrostatin-2. Peptides are colored according to significance. E. Three-dimensional model of RIPK1 determined using AlphaFold2.^37,89^ Peptides that were quantified using PELSA are indicated in green (significantly altered at each dose of Necrostatin-2) or pink (not significantly altered at any dose). Blue stretches represent regions of the protein with no quantified peptides. F. Linear model of OSBPL6. Each line in the upper panel represents the position of a quantified peptide in the context of the primary sequence (x-axis). The position of each line on the y-axis denotes its log_2_ fold change after treatment with each dose of Ralimetinib. Peptides are colored according to significance. The ORD is defined as Pfam PF01237 (via InterPro).^51,52^ G. Three-dimensional model of OSBPL6 determined using AlphaFold2.^37,89^ Peptides that were quantified using PELSA are indicated in green (significantly altered after 1 µM and 10 µM Ralimetinib treatment) or pink (not significantly altered at any dose). Blue stretches represent regions of the protein with no quantified peptides.

Across each of the 9 compounds (and 10 datasets) we found that 113 kinases total were engaged by one or more inhibitors at 100 nM and 1 µM doses (Figure 3B). For this set of 113 kinases, we asked if there was a correlation between the fraction of the primary sequence covered by a kinase domain and the fraction of altered peptides. The expectation was that proteins that were dominated by a kinase domain (like CDK2 and GSK3B) would have a high proportion of their total quantified peptides being altered, while larger multi-domain proteins (like MAP3K4 and ROCK2) would have a lower proportion of their total quantified peptides being altered (Figure 3B-C). Indeed, this appeared to be the case. While altered peptides were almost uniformly restricted to the kinase domains, we did occasionally observe altered peptides localizing outside of these regions (see GSK3B) although these peptides tended to be immediately adjacent to the kinase domain. Finally, MK-2206, which engages a site distal to the kinase domain, showed no significant alteration of peptides that mapped to the kinase domain but did induce the alteration of peptides proximal to the allosteric site (Figure 3C).

Next, we wanted to focus on a few specific examples to highlight the utility of our workflow. We detected a total of 19 RIPK1 peptides in native lysates treated with Necrostatin-2. All 13 peptides that localized to the kinase domain, which harbors the compound’s allosteric binding site, experienced a dose-dependent decrease compared to the DMSO control, consistent with proteolytic protection. The 6 peptides that localized outside of the kinase domain—mostly to predicted disordered regions—were unaltered (Figure 3D-E and S5A-B). Focusing on putative off-targets, we found strong evidence that Ralimetinib, an ATP-competitive p38 inhibitor, engaged OSBPL6. Upon mapping the altered peptides to the protein’s primary sequence and three-dimensional structural prediction, we found that each of the altered peptides localized to the ORD (PF01237) of OSBPL6,^51–53^ which normally binds hydrophobic oxysterol ligands (Figure 3F-G and S5C-D). Finally, we found a handful of kinases with altered peptides that were exclusively increased in abundance (Figure S6A-C). Decreases in peptide abundance are usually ascribed to direct ligand binding due to steric occlusion of protease cleavage, while increases in peptide abundance are often thought to be representative of changes in protein complex architecture or other structural rearrangements. Consistent with previous studies, we found that peptides mapping to BTK and MAP2K1 consistently experienced a dose-dependent increase in peptide abundance that localized to both kinase domain and non-kinase domain regions of the protein.^9,10^ Focusing on PKN2, we observed a dose-dependent increase in the abundance of kinase domain-localized peptides in response to AZD-5438, which means these sites become more accessible to protease cleavage in reference to the control (Figure S6C). Upon mapping the altered residues to the three-dimensional structural prediction of PKN2, the altered residues appeared to paint the outer surface of the kinase domain, potentially highlighting a protein-protein interaction interface although these data alone are not sufficient for drawing any definitive conclusions (Figure S6D-F).

### Using SL-TMT-PELSA to assess apparent compound binding affinity

A defining feature of PELSA, and other limited proteolysis strategies, is that they are sufficiently sensitive and dose responsive as to support the assignment of apparent compound binding affinities. While our initial three-dose experiments proved valuable for identifying high-confidence targets of each compound and allowed for a rough estimate of affinity, a minimum of 8 doses is required to assign apparent EC_50_ values to these interactions. Not only does it provide a valuable quantitative measure of ligand binding, but the ability to build complete binding curves provides further validation of putative interactions. To test SL-TMT-PELSA in this context, we selected three compounds from our initial survey—OTS167, BI 2536, and Ralimetinib—for dose-dependent analysis. Native K562 lysates were treated with DMSO or one of eight concentrations of each compound in duplicate thereby generating a single 18-plex for each inhibitor. The pooled samples were subjected to full offline fractionation and analyzed by LC-MS/MS (Figure 4A). Focusing on the validated targets of each compound, we found that our data supported the assignments of apparent EC_50_ values in line with previous assessments. For example, BI 2536 has a published IC_50_ of 0.83 nM for PLK1.^25^ To assign the protein-level EC_50_ value of BI 2536 for PLK1 using SL-TMT-PELSA, we fit four-parameter logistic (4PL) curves to the dose-dependent abundance values of 14 unique PLK1 peptides (R^2^ > 0.95; Figure 4B-C and S7A-D). The EC_50_ values for individual PLK1 peptides ranged from 980 pM to 2.79 nM with a median of 1.59 nM (Figure 4B). In addition to PLK1, we were also able to assign an apparent EC_50_ value to the other validated target of BI 2536, BRD4 (84 nM; Figure 4D).^54,55^ Likewise, the well-validated targets of Ralimetinib (p38) and OTS167 (CDK11B) also had EC_50_ values that were consistent with previous reports (Figure 4E-F and S7E-J).^23,56^ Focusing on OTS167, we were able to assign high-confidence EC_50_ values to 164 total proteins, the majority of which were protein kinases (Figure S8A-B). Importantly, these values spanned several orders of magnitude and correlated well with previous datasets, thus validating the quantitative power of these data (Figure S8A-C).^57^

**Figure 4.**
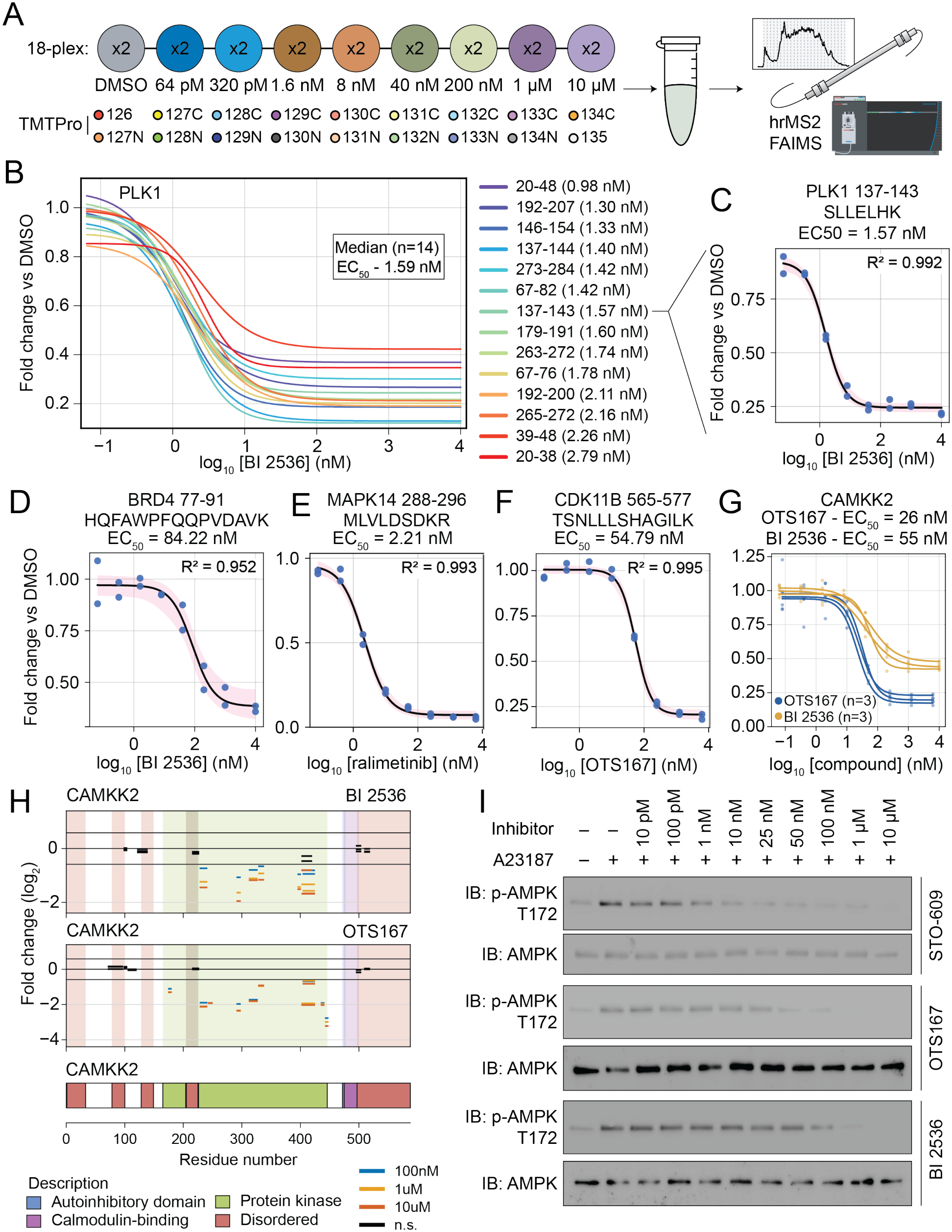
*Using SL-TMT-PELSA to assess apparent compound binding affinity.* A. Schematic of full dose response experimental setup. B. PLK1 peptide dose response to BI 2536 treatment. Each curve is one peptide’s four-parameter logistic (4PL) fit. The 14 peptides that are shown are those reaching an R^2^ > 0.95. The DMSO anchor (gray) was plotted one log below the lowest dose (64 pM). C-F. Dose response for the indicated peptide in response to the indicated treatment (x-axis). Each point is shown in blue. The black line represents the 4PL fit. The pink shaded band represents the 95% confidence interval. G. Dose response of selected peptides for CAMKK2 in response to OTS167 (blue) or BI 2536 (orange). Each point is shown in either blue or orange. Lines represent the 4PL fit for each peptide. The three highest confidence peptides from each dataset were selected. The reported EC_50_ values represent the mean of each individual peptide. H. Linear model of CAMKK2. Each line in the upper panels represents the position of a quantified peptide in the context of the primary sequence (x-axis). The position of each line on the y-axis denotes its log_2_ fold change after treatment with each dose of BI 2536 or OTS167. Peptides are colored according to significance. I. HeLa cells were pre-treated with each inhibitor (STO-609, OTS167, or BI 2536) at each dose or DMSO for 30 minutes. The cells were then treated with 10 µM A23187 (Ca2+ ionophore) or DMSO for 30 minutes. The resulting lysates were resolved by SDS-PAGE and immunoblotted for total AMPK or p-AMPK-T172.

Having now assessed the potency of these three compounds for each high-confidence target, we noticed that OTS167 and BI 2536 both appeared to engage CAMKK2 in its protein kinase domain with apparent EC_50_ values of 26 nM and 55 nM, respectively (Figure 4G-H). To validate these results, we sought to test the ability of each compound to inhibit CAMKK2 in a cell-based assay. Previous studies of this kinase in HeLa cells found that CAMKK2 phosphorylates AMPK at Thr172 in response to calcium.^58–60^ Therefore, we treated HeLa cells with increasing concentrations of OTS167, BI 2536, STO-609,^61^ a well-validated CAMKK2 inhibitor, or vehicle. After a brief incubation, the cells were stimulated with A23187, a calcium ionophore. Immunoblot analysis against p-AMPK-T172 and total AMPK revealed that each of the three compounds could inhibit CAMKK2-dependent phosphorylation of AMPK in HeLa cells thereby validating our PELSA data. As expected, the known CAMKK2 inhibitor, STO-609, was far more potent than either OTS167 or BI 2536, with an apparent complete inhibition in the low nanomolar range. Consistent with our PELSA data, OTS167 appeared to be more potent than BI 2536, with each compound inhibiting CAMKK2 at concentrations close to their PELSA-derived EC_50_ values (Figure 4I).

### targetDig combines SL-TMT-PELSA with GoDig as a strategy for discovering and validating protein-ligand interactions

Using our standard SL-TMT-PELSA workflow (with full fractionation), we were able to assign EC_50_ values to the high-confidence targets that we had previously identified in our three-dose experiments. However, this required a minimum of 24 hours of instrument time per compound to quantify the greater than 100,000 peptides needed to maximize our target coverage. Having already quantified 102,163 peptides in the 3-dose BI 2536 experiment, for example, we needed to quantify an additional 100,051 peptides in the 8-dose BI 2536 experiment to assign binding affinities. Importantly, from the original 3-dose experiment, we knew that this compound only had about a dozen high-confidence targets. Therefore, when we subsequently sought to define the EC_50_ values for each of these targets, we only needed to quantify about 50 peptides that mapped to the regions of those dozen targets that are susceptible to ligand-induced changes in protease accessibility. For each of our three examples, the peptides we needed to quantify to assess binding affinity represented a minute fraction of the total quantified peptides (Figure 5A). Acquiring an entire fully fractionated dataset, when only a few dozen to a few hundred peptides were required to assign binding affinities was an inefficient use of instrument time. Having already identified the targets, depth of coverage was no longer important. Instead, we needed to quantify the critical peptides with as much quantitative accuracy as possible.

**Figure 5.**
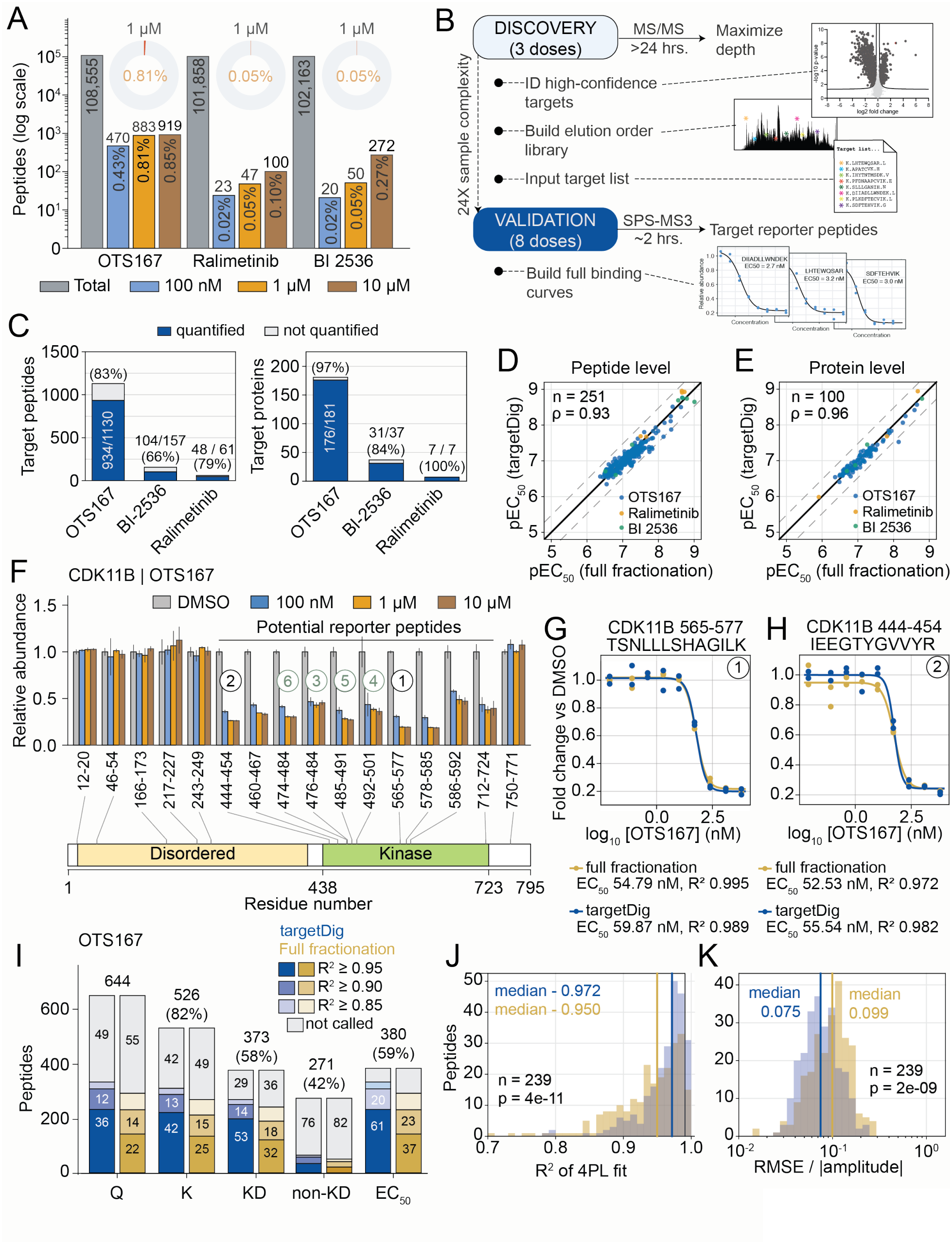
*targetDig combines SL-TMT-PELSA with GoDig as a strategy for discovering and validating protein-ligand interactions.* A. Depth and selectivity of the three indicated fully fractionated three-dose experiments. Gray bars represent the total number of quantified peptides. Colored bars represent the significantly altered peptides at each dose of inhibitor treatment. Ring plots highlight the percentage of significantly altered peptides at 1 µM, which represent high-confidence hits. B. targetDig involves two experimental phases. In the first (Discovery) phase, native lysates are treated with three doses of each compound (100 nM, 1µM, and 10 µM). The resulting peptides are subjected to full offline basic reversed-phase HPLC prior to LC-MS/MS analysis to maximize depth of coverage and determine high-confidence targets. These data can also be used to build an elution order library of PELSA-derived peptides and nominate reporter peptides that serve as a proxy for inhibitor binding. In the second (Validation) phase, native lysates are treated with eight doses of each inhibitor and DMSO. Reporter peptides are then quantified using extended SPS-MS3 scans in an unfractionated run to validate the interaction and assign an apparent EC_50_. C. targetDig success rate at the peptide- and protein-level. Success is defined as whether a target was quantified. D-E. Correlation of apparent pEC_50_ values at the peptide (D)- and protein (E)-level as determined by fully fractionated (x-axis) or targetDig (y-axis) experiments. Each peptide was required to have an R^2^ > 0.9 in both datasets (n = 251). Protein-level pEC50 values represent the median of each protein’s peptides. The solid line represents the identity. The dashed lines represent the bounds of a 3-fold difference. F. CDK11B peptide response to OTS167 in the three-dose discovery run. Bars are mean relative abundance against the vehicle channels. Error bars represent the standard deviation across replicates. 16 of the 40 CDK11B peptides quantified in the run are shown. The tracks below each peptide indicate their position in the primary sequence. The circled numbers represent reporter peptides that were targeted in the validation run. G-H. Dose-response for CDK11B 565–577 (G) and 444–454 (H) in the fully fractionated dose-response experiment (gold) and the targetDig experiment (blue). Lines represent the 4PL fits. I. Curve-calling yield by class for OTS167 dose-response experiments in the targetDig (blue) and fully fractionated (orange) datasets. The x-axis labels are as follows: Q – total quantified peptides in each dataset; K – peptides that map to protein kinases; KD – peptides localizing to kinase domains; non-KD – peptides not localizing to kinase domains; EC_50_ – peptides that yielded an apparent EC_50_ in either dataset. J. Distribution of 4PL R² for the 239 peptides with an EC*₅₀* called in both acquisitions. Vertical lines mark the medians. K. Distribution of 4PL RMSE divided by fitted amplitude (a signal-to-noise measure of fit quality) for the 239 peptides with an EC_50_ called in both acquisitions. Vertical lines mark the medians.

We imagined that this would be a good application of GoDig, a targeted proteomics workflow that performs real-time elution order calibration and spectral matching to identify target peptides and trigger SPS-MS3 scans for quantification.^62,63^ This strategy, which we call targetDig, requires two experimental phases (Figure 5B). In the first—or discovery—phase, native lysates are treated with three concentrations of each ligand. We then collect a fully fractionated dataset to maximize the depth of coverage and identify all high-confidence targets. In addition to identifying the targets, we also use these data to build an elution order library and nominate reporter peptides that we can use to quantify the affinity of the ligand for each target in a second run.^64,65^ A reporter peptide is a PELSA-derived tryptic peptide whose abundance changes in response to ligand binding and, therefore, serves as a proxy for measuring affinity in a dose-response experiment. In the second—or validation—phase, we prepare a second 18-plex that includes DMSO and a range of eight concentrations. By applying targetDig, we can eliminate any need for fractionation. Instead, we provide a list of reporter peptides and quantify these in an unfractionated run. Finally, this allows us to use extended SPS-MS3 scans, which should maximize our quantitative accuracy in this extremely complex sample.^66,67^

To test our targetDig workflow, we focused on those peptides that were altered in response to 1 µM treatment of OTS167, BI 2536, and Ralimetinib, along with other peptides whose abundance was not impacted by compound treatment as controls. In the end, our target lists included 1,130, 157, and 61 peptides for OTS167, BI 2536, and Ralimetinib, respectively (Figure 5C). Using our original three-dose dataset, we built elution order libraries to help quantify reporter peptides for each protein-inhibitor pair in an unfractionated sample. Focusing on OTS167, we achieved a high success rate at both the peptide- and protein-level and could quantify 83% of the targeted peptides, which ultimately mapped to 97% of protein-level targets (Figure 5C). Importantly, we found that the targetDig-derived EC_50_ values correlated well with our fully fractionated data at both the peptide- and protein-level (Figure 5D-E).

Next, we wanted to focus again on the primary targets of each compound to illustrate the targetDig workflow. CDK11B is a well-validated target of OTS167. From our discovery data, we found that several CDK11B peptides, each of which localize to the protein kinase domain, drop in abundance in response to OTS167 treatment. Each of these peptides could be used as reporter peptides in the validation phase (Figure 5F; numbered peptides). Using targetDig, we were able to quantify six of these peptides, each of which provided an EC_50_ value that closely matched that of the same peptide in the context of our fully fractionated runs (Figure 5G-H and S9A-D). The same was also true for PLK1 and BI 2536 (Figure S9E-G) as well as p38α and Ralimetinib (Figure S9H-J).

Finally, we wanted to assess the overall quality of the binding curves that were generated in the context of a fully fractionated sample vs. our targetDig runs. For this we focused on OTS167 due to its large number of targets. First, we considered the R^2^ value of the 4PL fits. Overall, targetDig provided consistently higher R^2^ values for peptides quantified using both strategies despite a significantly shorter acquisition time and increased sample complexity (Figure 5I-J). We next asked whether the targeted strategy also improved the precision of the individual fits. For each peptide we computed the root-mean-square residual of the 4PL fit normalized to the fitted amplitude (RMSE/|amplitude|), which expresses the scatter of the 18 dose points about the curve as a fraction of the response that peptide produces. Lower values indicate a better-determined curve and normalizing to amplitude makes the comparison insensitive to any difference in dynamic range between the two acquisition strategies. Across the 239 peptides for which an EC_50_ was called in both experiments, targetDig gave lower values than the fully fractionated analysis (median 0.075 versus 0.099; Wilcoxon signed-rank p = 2.0 × 10^−9^; Figure 5K).

### SL-TMT-PELSA reveals dynamics associated with protein-protein interactions in response to ligand binding

Using SL-TMT-PELSA and targetDig, we defined a comprehensive target engagement landscape for each compound in our study. Although these validated targets were dominated by kinases, many proteins lacking a kinase domain were also consistently altered. We reasoned that some of these changes might reflect perturbed protein-protein interactions rather than direct binding. To explore this possibility, we cross-referenced our high-confidence targets against CORUM and BioPlex to identify complexes in which two or more subunits were altered by the same treatment.^68–70^ This analysis yielded 75 unique co-altered pairs. Most changed in the same direction, while a subset shifted in opposite directions (Figure 6A). Many of these complexes contained at least one protein kinase, including the PI3K holoenzyme (PIK3CB/p110β with PIK3R1 and PIK3R2/p85β), CDK1 with CCNB1 and CCNB2, and MAP3K7 with TAB1 (Figure 6B). In each complex the kinase subunit showed the largest change at 1 µM OTS167. This led us to hypothesize that the non-kinase partners were responding indirectly to inhibitor binding by the kinase.

**Figure 6.**
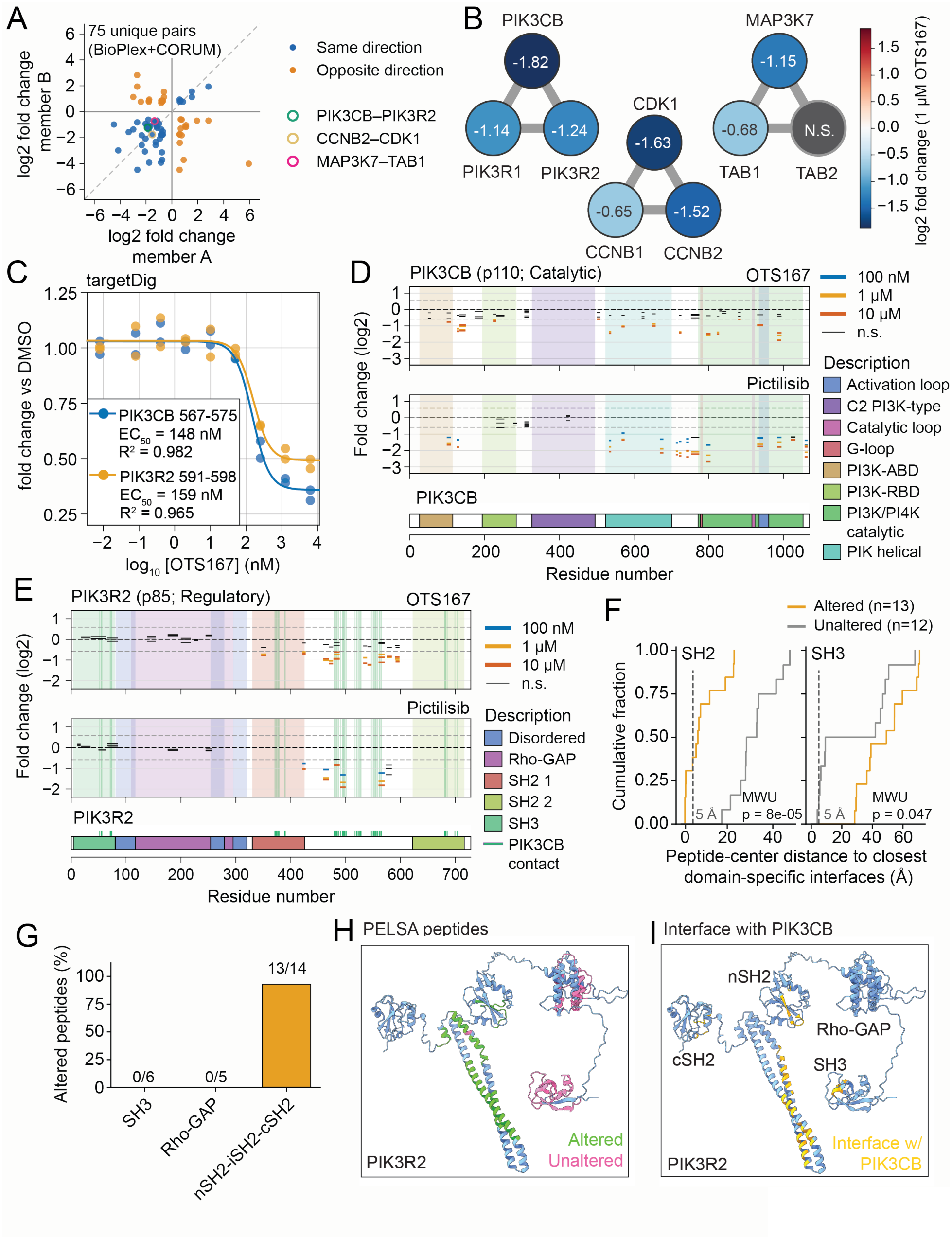
*SL-TMT-PELSA reveals dynamics associated with protein-protein interactions in response to ligand binding.* A. Each point is a protein pair drawn from a shared BioPlex community or CORUM complex in which both members responded to OTS167 treatment. The x- and y-axes are the log2 fold change of the most significant peptide for each protein. Blue points represent pairs in which peptides from both members change in the same direction and orange points represent pairs in which peptides change in the opposite direction. Specific pairs are highlighted with colored edges. CCNL1–CDK11B, a validated complex not in CORUM or BioPlex, is indicated with an open circle. B. Examples of complexes in which multiple members experienced a significant change in peptide abundance in response to OTS167 treatment. The values inside each node represent the log2 fold change of the most significantly shifted peptide at 1 µM OTS167 treatment. Edges represent STRING interactions^90^—all high confidence with a combined score ≥ 0.998. C. targetDig-generated dose-response curves for PIK3CB 567-575 (blue) and PIK3R2 591-598 (orange) in response to OTS167. Lines represent the 4PL fits. D. Linear model of PIK3CB. Each line in the upper panels represents the position of a quantified peptide in the context of the primary sequence (x-axis). The position of each line on the y-axis denotes its log_2_ fold change after treatment with each dose of OTS167 or Pictilisib. Peptides are colored according to significance. E. Linear model of PIK3R2. Each line in the upper panels represents the position of a quantified peptide in the context of the primary sequence (x-axis). The position of each line on the y-axis denotes its log_2_ fold change after treatment with each dose of OTS167 or Pictilisib. Peptides are colored according to significance. F. ECDF plots comparing the distance of altered and unaltered peptides to a PIK3CB-PIK3R2 contact residue in either the SH2 (left) or SH3 (right) regions of PIK3R2. Distance to contact residue was assessed from the centroid of each peptide (SH2 MWU p-value = 8x10^-5^; SH3 MWU p-value = 0.047). Dashed line represents 5 angstroms. G. Localization of altered peptides across the structured domain regions of PIK3R2. H. PELSA-responsive peptides mapped onto the predicted PIK3R2 structure (AlphaFold 2 prediction).^89^ I. Structure of PIK3R2 (AlphaFold 2 prediction)^89^ highlighting the protein-protein interface with PIK3CB.

We first focused on PI3K. The catalytic (PIK3CB/p110β) and regulatory (PIK3R2/p85β) subunits responded almost identically to OTS167, with targetDig EC_50_ values of 148 nM and 159 nM, respectively (Figure 6C). Peptide-level mapping showed that both OTS167 and Pictilisib, a well-validated PI3K inhibitor, altered peptides within the PIK3CB catalytic domain, consistent with active-site engagement (Figure 6D).^27^ Pictilisib altered more of these peptides and did so at lower concentrations, in line with its higher potency against PI3K. Both compounds also altered a distinct subset of PIK3R2 peptides concentrated in the first SH2 domain and the inter-SH2 region, while peptides in the SH3 and Rho-GAP domains were unchanged (Figure 6E).

To test whether these PIK3R2 changes localized to the PIK3CB interface, we generated a structural model of the PIK3CB-PIK3R2 heterodimer with ColabFold (V1.5.5)^71^ implementing the AlphaFold-Multimer version 3 model^72^ (ipTM = 0.83) and defined the PIK3R2 residues that contact PIK3CB (Figure 6E and S10A-B). We then calculated the centroid distance from each quantified PIK3R2 peptide to the nearest contact residue in either the SH2 (nSH2-iSH2-cSH2) or SH3 domains. Altered peptides sat significantly closer than the unaltered peptides to the SH2 domain interfaces (median 7.2 Å vs 30.7 Å; MWU p = 8x10^-5^; Figure 6F). This was not the case for the SH3 domain contacts (median 49.1 Å vs 25.5 Å; MWU p = 0.047; Figure 6F). Mapping each PIK3R2 peptide onto its primary sequence and predicted structure confirmed that all altered peptides localize exclusively to the SH2 region and that they overlap with the interface, most prominently along the iSH2 coiled coil (Figure 6G-I). Together, these data suggest that inhibitor binding at the PIK3CB active site propagates to the regulatory subunit through stabilization of the p110β-p85β interface. This behavior was not unique to PI3K. Closer inspection of the CDK1-CCNB2 complex (ipTM = 0.93) also suggested that OTS167-altered CCNB2 peptides sat closer to the CDK1 interface than unaltered peptides (Figure S11A-F). These results intimate that inhibitor-induced stabilization of kinase-partner interfaces may be a general consequence of kinase inhibitor binding. Furthermore, they demonstrate that SL-TMT-PELSA can capture these indirect, interaction-dependent effects alongside direct target engagement.

## Discussion

In this study, we developed SL-TMT-PELSA, a plate-based workflow that couples the peptide-centric local stability assay to isobaric sample multiplexing. Because PELSA reads out ligand binding through individual peptides, its performance depends on the accuracy and completeness of peptide-level quantitation.^9^ By measuring every peptide in every sample from the same spectra, the TMT-based workflow eliminated missing values.^17^ Furthermore, when coupled with offline fractionation and FAIMS, we were able to minimize the ratio compression associated with MS2-level quantitation^20,67,73^ and achieve a median CV less than 10% across replicate groups while quantifying more than 100,000 peptides per plex. Importantly, depth could be further increased through the implementation of more extensive fractionation, the extension of analytical gradients, and enhanced instrumentation, which enables users to balance efficiency with depth of coverage, while maintaining a high level of quantitative accuracy. Paired with PELICAN, which integrates hit calling with domain annotations, structural predictions, and more, the workflow provides an end-to-end platform for target deconvolution and maximizes the utility of individual datasets.

Our comparison with PISA reinforces how the resolution of a stability readout shapes what it can detect and what it might miss. PISA integrates solubility changes across the entire protein, so even one or two quantified peptides can be enough to assign an interaction.^5,6,48^ PELSA, on the other hand, reports binding only when a quantified peptide falls within a region whose protease accessibility changes.^9^ This dichotomy is nicely illustrated by STK10 in response to OTS167 treatment. Indeed, STK10 passes as a significant hit at all three doses when analyzed by PISA, even though only two STK10 peptides were quantified in the experiment. STK10 was not flagged as a hit by PELSA at any dose, despite quantifying a total of 20 peptides. Upon closer inspection, we found that none of the 20 STK10 peptides that were quantified in the PELSA experiment localized in the kinase domain and instead were distributed across the C-terminal half of the protein that is annotated to be largely disordered. Conversely, PELSA identified targets such as CDK17 for AZD-5438 that produced no measurable solubility shift by PISA. This is consistent with previous observations that not every protein-ligand interaction induces a measurable change in thermal stability of the target.^4,8^ Together, these observations argue that the two methods are complementary and that using both yields a more complete roster of targets than either can deliver independently. Importantly, the peptide-level readout also carries information that protein-level methods cannot provide. Altered peptides were enriched in kinase domains for ATP-competitive inhibitors. They localized within the kinase domain of RIPK1 for the allosteric inhibitor Necrostatin-2 but near the distal allosteric site for MK-2206. Furthermore, the PELSA data also placed the Ralimetinib-OSBPL6 interaction within the sterol-binding ORD. Site-level information of this kind can, therefore, often provide testable hypotheses with respect to binding mode. While decreases in peptide abundance (increased proteolytic protection) are most commonly ascribed to direct ligand binding, peptides that increase in abundance (decreased proteolytic protection) remain harder to interpret. These changes likely reflect indirect effects such as conformational rearrangement or altered complex assembly, as suggested for PKN2.

Beyond identifying targets, SL-TMT-PELSA supported the assignment of apparent affinities that agreed with published values for PLK1, BRD4, p38α, and CDK11B, and extended these measurements to more than 100 OTS167 targets, which matched previous kinobeads data.^57^ The breadth of the OTS167 target landscape is notable. OTS167 was developed as a MELK inhibitor,^22^ yet genetic studies have recently shown that MELK is dispensable for the proliferation of many cancer cell lines, and the antiproliferative activity of the closely related compound OTS964 has been attributed to CDK11B.^56,74–77^ Our finding that OTS167 engages both MELK and CDK11B, along with more than 100 additional proteins at 100 nM, is consistent with this view. It also shows how proteome-wide affinity measurements can inform the mechanism of action of promiscuous compounds. For example, CAMKK2 emerged as a shared off-target of OTS167 and BI 2536, with apparent EC_50_ values of ∼26 nM and ∼55 nM, respectively. Cell-based assays confirmed that each compound could inhibit this kinase at concentrations close to the PELSA-derived EC_50_ values thereby supporting the relevance of these measurements. Importantly, PELSA-derived EC_50_ values should always be treated as apparent affinities. Diluted lysates do not reproduce cellular ATP concentrations, subcellular compartmentalization, or regulatory post-translational modifications, all of which can shift the potency of ATP-competitive inhibitors. Cell-based validation therefore remains an essential complement to lysate-based profiling. While we focused on lysate-based PISA experiments in this study to present a fair comparison of the two approaches, we propose that pairing live cell-based PISA experiments with lysate-based PELSA might make the ideal combination for fully defining compound mechanism of action.

The targetDig workflow builds on a simple observation. Once a compound’s targets are known, additional proteome depth no longer adds value, and quantitative precision becomes the priority. For BI 2536, the peptides needed to assign affinities to its roughly one dozen high-confidence targets made up a tiny fraction of the more than 100,000 quantified in a fully fractionated experiment. By using the discovery dataset to build elution-order libraries and nominate reporter peptides, targetDig quantified 83% of targeted OTS167 peptides, covering 97% of protein-level targets, from an unfractionated run. The resulting EC_50_ values agreed with those from fully fractionated data and produced curves of slightly higher quality (higher R² values and lower amplitude-normalized residuals) despite a fraction of the acquisition time. This discovery-to-validation design is well suited to the iterative questions that drive chemical biology. Examples include profiling analog series to guide structure-activity relationships and comparing engagement across cell lines or tissues. In this current iteration, targetDig depends on a prior discovery experiment and cannot nominate new targets during the validation phase; however, we envision the opportunity to create generalized target lists of reporter peptides that could be used to rapidly screen a subset of the proteome using targetDig. In the context of protein kinases, for example, we hope to assemble a kinome-wide roster of reporter peptides that will allow us to assess compound engagement against the entire kinome in a single unfractionated sample.

Finally, our data indicate that PELSA reports on more than direct binding. Among 75 co-altered pairs of complex subunits, the non-kinase regulatory partners of PIK3CB/p110β (PIK3R2/p85β) and CDK1 (CCNB2) showed altered peptides that clustered at their predicted interfaces with the kinase subunit. Practically, some non-kinase hits in PELSA datasets likely reflect indirect, interaction-dependent effects. Considering complex membership, and where altered peptides sit relative to predicted interfaces, offers a strategy for differentiating these hits from direct binders. Biologically, these data suggest that ATP-competitive inhibitors can remodel the architecture of kinase holoenzymes beyond simply blocking catalysis. For PI3Kβ, whose basal activity is restrained by inhibitory contacts from the nSH2, iSH2, and cSH2 domains of p85, this raises the possibility that active-site inhibitors reinforce an autoinhibited state of the holoenzyme.^78,79^ Pairs that shifted in opposite directions and peptides that increased in abundance on known targets, including BTK and MAP2K1, suggest that inhibitors can destabilize assemblies as well. These conclusions rest on predicted structures and, for CCNB2, on a small number of altered peptides. Weak or transient complexes may also be disrupted by dilution in lysate. Orthogonal methods such as cross-linking mass spectrometry, together with PELSA performed in intact cells, will be needed to test these models directly. More broadly, our results position PELSA as a readout of both target engagement and the structural consequences of binding that propagate beyond the binding site itself.

## Acknowledgements

We would like to acknowledge the Gygi lab for advice and technical assistance concerning methods development, experimental implementation, and data interpretation. We would also like to acknowledge funding from the National Human Genome Research Institute (HG006673) to SPG and ELH.

## Methods

### Cell culture

K562 cells were cultured in RPMI-1640 medium supplemented with 10% fetal bovine serum. Cells were grown to approximately 1x10^6^ cells/mL, washed with phosphate-buffered saline, and flash frozen in liquid nitrogen. Cell pellets were stored at –80 °C until ready for use. HeLa cells were cultured in Dulbecco’s Modified Eagle’s Medium supplemented with 10% fetal bovine serum. Cells were grown until ∼80% confluency, harvested by scraping, washed with phosphate-buffered saline, and flash frozen in liquid nitrogen. Cell pellets were stored at –80 °C until ready for use.

### SDS-PAGE and western blotting

HeLa cell lysates were combined with Laemmli buffer and resolved on Mini-PROTEAN TGX Stain-Free gels (Bio-Rad). Gels were transferred to an Immuno-Blot PVDF membrane (Bio-Rad) using a TransBlot Turbo (High MW program; Bio-Rad). Membranes were immunoblotted with antibodies against AMPK (Cell Signaling Technologies (CST), 5831) and p-AMPK T172 (CST, 2535). Following primary antibody, membranes were incubated in goat anti-rabbit IgG-HRP secondary antibody (Bio-Rad, 1706515).

### HeLa cell calcium stimulation

HeLa cells were seeded into 6-well plates at a density of 250,000 cells per well. 24 hours later each inhibitor (OTS167, BI 2536, and STO-609) was added at the indicated concentration along with fresh media. The inhibitors were allowed to incubate with the cells for 30 minutes. 10 µM A23187 (Ca2+ ionophore) or DMSO was added to the appropriate wells. After thirty minutes the cells were washed with ice-cold PBS and lysed using 1X TBS (Fisher, BP2471-1) with 1% Triton-X100 (Thermo Scientific, A16046) supplemented with protease and phosphatase inhibitors (Pierce, A32959).

#### SL-TMT-PELSA

Ten PELSA datasets were analyzed, covering nine compounds: OTS167 (run twice; one dataset was acquired on an Orbitrap Eclipse while the other was acquired on an Orbitrap Astral), Ralimetinib, OTS514, BI 2536, MK-2206, Necrostatin-2, GSK-LSD1, AZD-5438 and Pictilisib. Each dataset comprises a vehicle control and three drug concentrations (100 nM, 1 µM, 10 µM) in four replicates per condition, acquired as a single 16-channel TMT set. Channel intensities were scaled to percent-of-total within each peptide, so the sixteen values of a peptide sum to 100.

Frozen K562 pellets were thawed on ice and resuspended in lysis buffer (1 X PBS pH 7.4, 1 mM MgCl_2_, protease inhibitor). The proteomes were extracted using successive rounds of freezing and thawing (3 cycles; freeze in liquid nitrogen; thaw on a 37 °C heat block for 3 minutes). The extracts were spun at 20,000 x *g* for 10 min to separate the insoluble fraction. The resulting crude extract was diluted to 2 mg/mL in lysis buffer. Each compound was added to lysis buffer at a 2 X concentration (200 nM, 2 μM or 20 μM) and arrayed across the 96-well PCR plate (50 μL per well). To initiate the experiment, an equal volume of native lysate (50 μL) was transferred to the 96-well PCR plate to achieve a final protein concentration of 1 mg/mL and compound concentration of 100 nM, 1 μM, or 10 μM, and incubated for 20 minutes. After incubation, 50 μL of sample (50 μg proteome) was transferred to a round-bottom 96-well plate that was preloaded with 25 μg trypsin (Sigma, T1426; 5 μL at 5 μg/μL) using an Agilent Bravo liquid handler or Rainin MicroPro96. The reactions were incubated for 4 minutes at room temperature with gentle shaking. After the 4-minute incubation, 165 μL of 8 M Guanidinium-HCl in 200 mM EPPS pH 8.5 was transferred to each well to achieve a final guanidinium concentration of 6 M thereby quenching trypsin’s protease activity. Peptides were reduced with 5 mM tris(2-carboxyethyl)phosphine hydrochloride), alkylated with 10 mM iodoacetamide, and quenched with 10 mM dithiothreitol. The resulting peptides from each sample were desalted using Empore 6100 C18-HD Stage Tips (CDS; 6-layer; 70-2019-1010-9EA). The elutions were dried to completion in preparation for TMT-labeling. Dried peptides were resuspended in 50 μL of 200 mM EPPS pH 8.5 with 33% acetonitrile. 100 μg of each TMTpro reagent was added to the appropriate sample and incubated at room temperature while shaking at 1000 rpm. Following confirmation of satisfactory labelling (>97%), excess TMT was quenched by the addition of hydroxylamine to a final concentration of 0.3%. Each sample was combined to make a single pooled sample. Acetonitrile was removed by evaporation on a speed-vac. The pooled mixture was acidified with formic acid and de-salted using a 50 mg Sep-pak (Waters; WAT054960). The elution was dried to completion and solubilized in 5% acetonitrile, 10 mM ammonium bicarbonate pH 8 in preparation for offline fractionation.

### Lysate-based PISA

Frozen K562 pellets were thawed on ice and resuspended in lysis buffer (1 X PBS pH 7.4, 1 mM MgCl_2_, protease inhibitor). The proteomes were extracted using successive rounds of freezing and thawing (3 cycles; freeze in liquid nitrogen; thaw on a 37 °C heat block for 3 minutes). The extracts were spun at 20,000 x *g* for 10 min to separate the insoluble fraction. The resulting crude extract was diluted to 2 mg/mL in lysis buffer. Each compound was added to lysis buffer at a 2 X concentration (200 nM, 2 μM or 20 μM). To initiate the experiment, an equal volume of native lysate and treatment buffer were combined, to achieve a final protein concentration of 1 mg/mL and compound concentration of 100 nM, 1 μM, or 10 μM, and incubated for 20 minutes. After incubation, an equal volume of each sample was transferred to 10 PCR tubes. The PCR tubes were heated across a thermal gradient ranging from 48°C to 58°C for 3 min to induce thermal denaturation. An equal volume from each PCR tube was pooled. Extracted samples were spun at 21,000 x *g* for 90 min to separate insoluble aggregates from soluble protein. An equal volume from each soluble fraction was collected and prepared for LC-MS/MS analysis.

### LC-MS sample preparation

PISA soluble fractions (25 µg protein) were diluted in prep buffer (400 mM EPPS pH 8.5, 1% SDS, 10 mM tris(2-carboxyethyl)phosphine hydrochloride) and incubated at room temperature for 10 min. Iodoacetamide was added to a final concentration of 10 mM to each sample and incubated for 25 min in the dark. Finally, DTT was added to each sample to a final concentration of 10 mM. A buffer exchange was carried out using a modified SP3 protocol.^80,81^ Briefly, ∼250 µg of Cytiva SpeedBead Magnetic Carboxylate Modified Particles (65152105050250 and 4515210505250), mixed at a 1:1 ratio, were added to each sample. 100% ethanol was added to each sample to achieve a final ethanol concentration of at least 50%. Samples were incubated with gentle shaking for 15 min. Samples were washed three times with 80% ethanol. Protein was eluted from SP3 beads using 200 mM EPPS pH 8.5 containing trypsin (Thermo Fisher Scientific, 90305R20) and Lys-C (Wako, 129–02541). Samples were digested overnight at 37 °C with vigorous shaking. Acetonitrile was added to each sample to achieve a final concentration of ∼33%. Each sample was labelled, in the presence of SP3 beads, with ∼60 µg of TMTPro 16plex reagents (Thermo Fisher Scientific). Following confirmation of satisfactory labelling (>97%), excess TMT was quenched by addition of hydroxylamine to a final concentration of 0.3%. The full volume from each sample was pooled and acetonitrile was removed by vacuum centrifugation for 1 hr. The pooled sample was acidified using formic acid and peptides were de-salted using a Sep-Pak 50 mg tC18 cartridge (Waters; WAT054960). Peptides were eluted in 70% acetonitrile, 1% formic acid and dried by vacuum centrifugation. The peptides were resuspended in 10 mM ammonium bicarbonate pH 8, 5% acetonitrile and fractionated by basic pH reverse phase HPLC. In total 24 fractions were collected. The fractions were dried in a vacuum centrifuge, resuspended in 5% acetonitrile, 1% formic acid and desalted by stage-tip. Finally, peptides were eluted in 70% acetonitrile, 1% formic acid, dried, resuspended in 5% acetonitrile, 5% formic acid, and analyzed by LC-MS/MS.

### Offline basic reversed phase fractionation

TMT labeled peptides were solubilized in 5% acetonitrile/10 mM ammonium bicarbonate, pH 8.0 and separated by an Agilent 300 Extend C18 column (3.5 μm particles, 4.6 mm ID and 250 mm in length). An Agilent 1260 binary pump coupled with a photodiode array (PDA) detector (Thermo Fisher Scientific) was used to separate the peptides. A 45-min linear gradient from 10% to 40% acetonitrile in 10 mM ammonium bicarbonate pH 8.0 (flow rate of 0.25 mL/min) separated the peptide mixtures into a total of 96 fractions. A total of 96 fractions were consolidated into 24 samples in a checkerboard fashion and vacuum dried to completion.

### Mass spectrometry data acquisition – Orbitrap Eclipse

Total proteome data were collected on Orbitrap Eclipse mass spectrometer (ThermoFisher Scientific) coupled to a Proxeon EASY-nLC 1000 (or 1200) LC pump (ThermoFisher Scientific). Peptides were separated using a 120-minute gradient at 500–550 nL/min on a 30 cm column (i.d. 100 μm, Accucore, 2.6 μm, 150 Å) packed inhouse. High-field asymmetric-waveform ion mobility spectrometry (FAIMS) was enabled during data acquisition with compensation voltages (CVs) set as −40 V, −60 V, and −80 V.^20^ MS1 data were collected using the Orbitrap (Resolution – 60,000; Scan range – 400–1600 Th; Automatic gain control (AGC) -4×10^5^; Normalized AGC target – 100%; maximum ion injection time – 50ms). Determined charge states between 2 and 6 were required for sequencing, and a 90 s dynamic exclusion window was used. Data dependent mode was set as cycle time (1 s). MS2 scans were collected in the orbitrap after high-energy collision dissociation (HCD) fragmentation (Resolution – 50,000; AGC target – 1×10^5^; Normalized AGC target – 200%; Normalized collision energy – 36; Isolation window – 0.5 Th; Maximum ion injection time – 86ms).

### Mass spectrometry data acquisition – Orbitrap Astral

Samples were analyzed on an Orbitrap Astral mass spectrometer (ThermoFisher Scientific) coupled to a Vanquish Neo liquid chromatography system. Peptides were separated on IonOptics Gen4 (75 µm i.d. × 25.0 cm) at a flow rate of 320 nL/min over a 66.5 min gradient. The gradient was programmed as 0 min: 5%B, 0.1 min: 6%B, 66.5 min: 30%B, 68.5 min: 99%B, 69.5 min: 99%B, 70.5 min: 10%B, 71.5 min: 10%B, 73 min: 99%B, 75 min: 99%B. Total run time was 75 min. The mass spectrometer was operated in positive ion mode with a spray voltage of 1800 V, an ion transfer tube temperature of 280 °C and an RF lens setting of 50%. FAIMS was used with compensation voltages of -35, -45, -55, -60, -70 V, each acquired as a separate experiment within the cycle. Data were acquired in data-dependent acquisition (DDA) mode. Full MS scans were acquired in the Orbitrap analyzer at a resolution of 60,000 (at m/z 200) over an m/z range of 350-1350. The automatic gain control target was 2,000,000 (normalized AGC target 200%) and the maximum injection time was 50 ms. The 35 most intense precursors were selected for fragmentation in each cycle. Only precursors with charge states 2-5 were selected, with a minimum intensity threshold of 5,000. Dynamic exclusion was applied for 20 s. Selected precursors were isolated with an isolation window of 0.7 m/z and fragmented by HCD (normalized collision energy was 35%). Fragment ions were analyzed in the Astral analyzer over an m/z range of 110-2000. The MS2 automatic gain control target was 10,000 (normalized AGC target 100%) and the maximum injection time was 25 ms.

### targetDig reporter peptide selection and libraries

Reporter peptides were selected from the three-dose SL-TMT-PELSA dataset for each compound. Generally, GoDig target lists were built from peptides with a |fold change| > 1.5 and an adjusted p-value < 0.05 at 10 µM. If the peptide had multiple PSMs in the discovery data, charge state and FAIMS compensation voltage (CV) were taken from the PSM with the highest summed TMT S/N. For each compound, a spectral library and an elution order library were built from the three-dose dataset using GoDig.

### Mass spectrometry data acquisition – targetDig

targetDig data were collected on an Orbitrap Eclipse mass spectrometer coupled to a Proxeon EASY-nLC 1200 LC pump (ThermoFisher Scientific). Unfractionated peptides were separated on a 30 cm column (i.d. 100 μm, Accucore, 2.6 μm, 150 Å) packed inhouse using a 120 min gradient at 500 nL/min. FAIMS was enabled during data acquisition, with survey scans at CVs of −40 V, −60 V, and −80 V. MS1 data were collected using the Orbitrap (Resolution – 60,000; Scan range – 400–1600 Th; Automatic gain control (AGC) -4×10^5^; Normalized AGC target – 100%; maximum ion injection time – 50ms). Targeted acquisition was controlled in real time by GoDig. Briefly, targets were scheduled by elution order, which was calibrated every 0.25 min against the elution order library using ion trap CID MS2 scans of the six most intense MS1 precursors. Target precursors were detected either by multiplexed Orbitrap MS1-SIM scans or by ion trap HCD trigger scans. Each detected target was then analyzed by an Orbitrap HCD MS2 scan that was compared with the ten most intense fragments of the library spectrum. Each matching target MS2 was followed by an ion trap prescan of the reporter ion region and an SPS-MS3 scan with maximum ion injection time ranging from 1,500–3,000 ms.

### Mass spectrometry data analysis

Raw files were first converted to mzXML, and monoisotopic peaks were assigned using Monocle.^82^ Database searching included all human entries from UniProt (downloaded on February 25^th^, 2020). The database was concatenated with one composed of all protein sequences in the reversed order.^83^ Sequences of common contaminant proteins (e.g., trypsin, keratins, etc.) were appended as well. Searches were performed with Comet^84^ using a 50 ppm precursor ion tolerance and 0.02 Da product ion tolerance. TMT on lysine residues and peptide N termini (+304.207 Da) and carbamidomethylation of cysteine residues (+57.0215 Da) were set as static modifications, while oxidation of methionine residues (+15.9949 Da) was set as a variable modification. Peptide-spectrum matches (PSMs) were adjusted to a 1% false discovery rate (FDR).^83^ PSM filtering was performed using linear discriminant analysis (LDA) as described previously^85^ while considering the following parameters: expect, Δexpect, missed cleavages, peptide length, charge state, fraction of ions matched, and precursor mass accuracy. Each run was filtered separately. Protein-level FDR was subsequently estimated at a data set level. For each protein across all samples, the posterior probabilities reported by the LDA model for each peptide were multiplied to give a protein-level probability estimate. Using the Picked FDR method^86^ proteins were filtered to the target 1% FDR level. TMT reporter ion intensities were measured using a 0.003 Da window around the theoretical *m/z* of each reporter ion. Proteins were quantified by summing reporter ion counts across all matching PSMs. Reporter ion intensities were adjusted to correct for the isotopic impurities of the different TMT reagents according to manufacturer specifications. Peptides were filtered to exclude those with a summed signal-to-noise (SN) <160 or 180 across all TMT channels. For data collected on the Orbitrap Astral, an added resolution filter was enabled (> 40000). To control for different total protein loading within a TMT experiment, the summed protein quantities of each channel were adjusted to be equal within the experiment.

For targetDig quantitation, reporter ion S/N values for all TMTpro channels were extracted from each SPS-MS3 scan with GoDig.^62^ Scans with a summed S/N ≥ 180 across the 18 channels were retained. A peptide was counted as quantified when at least one SPS-MS3 scan of any of its precursors passed this filter in any injection, and a protein was counted as quantified when at least one of its targeted peptides was quantified.

### Statistical analyses

#### SL-TMT-PELSA hit calling with PELICAN

Peptide-level quantification was performed in R (v4.6.1) using data.table (v1.18.4). PSMs mapping to contaminant proteins were removed. Reporter-ion signal-to-noise values were summed across PSMs sharing the same protein, peptide sequence and start/end position. Within each peptide, channel values were then scaled to sum to 100. Zero intensities were treated as missing values, with no imputation, and the scaled values were log2-transformed. Differential abundance was assessed with limma (v3.68.5; Bioconductor 3.23). A linear model without an intercept, with one coefficient per treatment group, was fit to each peptide. Each dose was compared with vehicle by contrasts, and variances were moderated by empirical Bayes (eBayes, default settings). P-values were adjusted for multiple testing within each contrast by the Benjamini–Hochberg method. Each TMT plex was analyzed independently. Hits were called at each dose with an adjusted p-value < 0.05 and a fold change ≥ 1.5. Any protein with at least 1 peptide meeting this threshold was counted as a hit protein.

#### PISA hit calling

PISA data were analyzed using Perseus.^87^ Significant changes were determined using a permutation-based FDR with the following settings – FDR – 0.05, S0 – 0.1, and number of randomizations – 250. Individual fold change values were calculated in reference to the mean of the vehicle-treated samples.

#### Protein identity

A protein is one distinct UniProtKB identifier as written in the processed peptide table, resolved at the isoform level or collapsed to canonical isoform. Kinases were defined to include all reviewed human UniProt entries with protein kinase activity (GO:0004672), retrieved from UniProtKB release 2026_03.

##### Kinase domain annotations

Catalytic domain boundaries were taken from UniProt Domain features: annotations whose description began with "Protein kinase", together with the "PI3K/PI4K catalytic" domain of PI3K-family members, which was included so that PI3K-family kinases were not excluded on the basis of annotation nomenclature alone. For proteins carrying more than one such annotation, the catalytic region was defined as the envelope spanning the first annotated start to the last annotated end. A peptide was assigned when it shared at least one residue with an annotated catalytic domain.

#### Peptide-level PELSA hits

A peptide is defined as a significant hit when it has an adjusted p-value < 0.05 and a |log_2_ fold change| > 0.585 (1.5-fold). For PELSA protein-level volcano plots, the protein is represented by the peptide with the lowest adjusted p-value.

#### Methionine oxidation

Peptides whose *PeptideSequence* contains M* were removed before plotting.

#### Kinase domain enrichment analysis

For each dataset and dose, a 2 × 2 table was built over the peptides of protein kinases that carry a kinase-domain envelope: altered in-domain, altered out-of-domain, not-altered in-domain, not-altered out-of-domain. Backgrounds are peptides of kinase proteins. Odds ratios are the conditional maximum-likelihood estimate of the noncentral hypergeometric odds ratio (SciPy 1.17.1), which differs from the sample estimate ad/bc by less than 0.1 % at these table sizes. Error bars are the exact conditional two-sided 95 % confidence interval of that estimate. P-values are the one-sided Fisher exact test for enrichment. Benjamini–Hochberg correction was applied within each dose across the nine datasets with a defined p-value.

#### EC50 fitting

Starting from median-normalized data for fully fractionated run or unnormalized data for targetDig runs, fold change at each dose was determined by dividing each channel intensity by the mean of the two vehicle channels. The fold change values at each concentration were fit to ligand concentrations using a four-parameter logistic in log10 dose space in R (4.5.3) using the drc package (version 3.0.1). Before fitting, peptides were required to show a mean ratio differing from 1.0 by at least 30% at the highest ligand concentration, with the same direction of change already present at the second-highest concentration. Stabilized peptides decrease in abundance (ratio below 1) and destabilized peptides increase (ratio above 1). R2 is reported as the squared Pearson correlation between the fitted and observed values. A peptide was called a dose-responsive (candidate) peptide when all the following criteria were met: the fit converged with an R2 > 0.9; EC50 estimates fell within the tested concentration range; the spread of pEC50 across replicates was ≤ 0.5; and the widest 95% confidence interval on log10 EC50 across replicates was ≤ 2.5 log10 units. The median of all candidate peptides was used to assign protein-level affinity measures unless otherwise stated in the figure legends.

### Structural predictions

For individual proteins, AlphaFold DB^35^ (version 6) models were used: AF-Q13546-F1 (RIPK1), AF-Q9BZF3-F1 (OSBPL6), AF-Q16513-F1 (PKN2). Structural models were rendered in ChimeraX.^88^ Per-residue pLDDT and PAE plots were used to assess the confidence of each model.

Pairs of interacting proteins were modeled using ColabFold 1.5.5^71^ implementing version 3 of the AlphaFold-Multimer model.^72,89^ Five models were produced for each protein pair, allowing three recycles per job. Models were ranked according to ‘multimer’ score, and the top-scoring model was used for analysis. Modeling was performed on GPUs accessible via the Harvard Medical School high-performance computing cluster. For purposes of modeling, each protein was represented with its canonical protein sequence provided by UniProt.^38^

Interface residues were identified for each protein pair using the following criteria. First, pairs of residues from each protein were filtered to identify those whose alpha carbons resided within 8 Å of each other. Second, these pairs were filtered to remove those for which one or both amino acids were assigned pLDDT scores below 50. Third, if the minimum predicted alignment error (PAE) for the pair exceeded 10 Å, the pair was removed. Pairs that passed all these filters were considered interface residues.

### Software

Analysis was performed using Python 3.11 (pandas, NumPy, SciPy) or R (v4.5.3 and v4.6.1; drc version 3.0.1), and Perseus. Figures rendered with Matplotlib as editable vector output. ChimeraX^88^ was used for structural models.

## Data and code availability

Raw mass spectrometry data, processed data tables, and the PELICAN source code will be made publicly available upon publication in a peer-reviewed journal. Requests for information should be directed to the corresponding author.

---

**Supplemental Figure 1.**
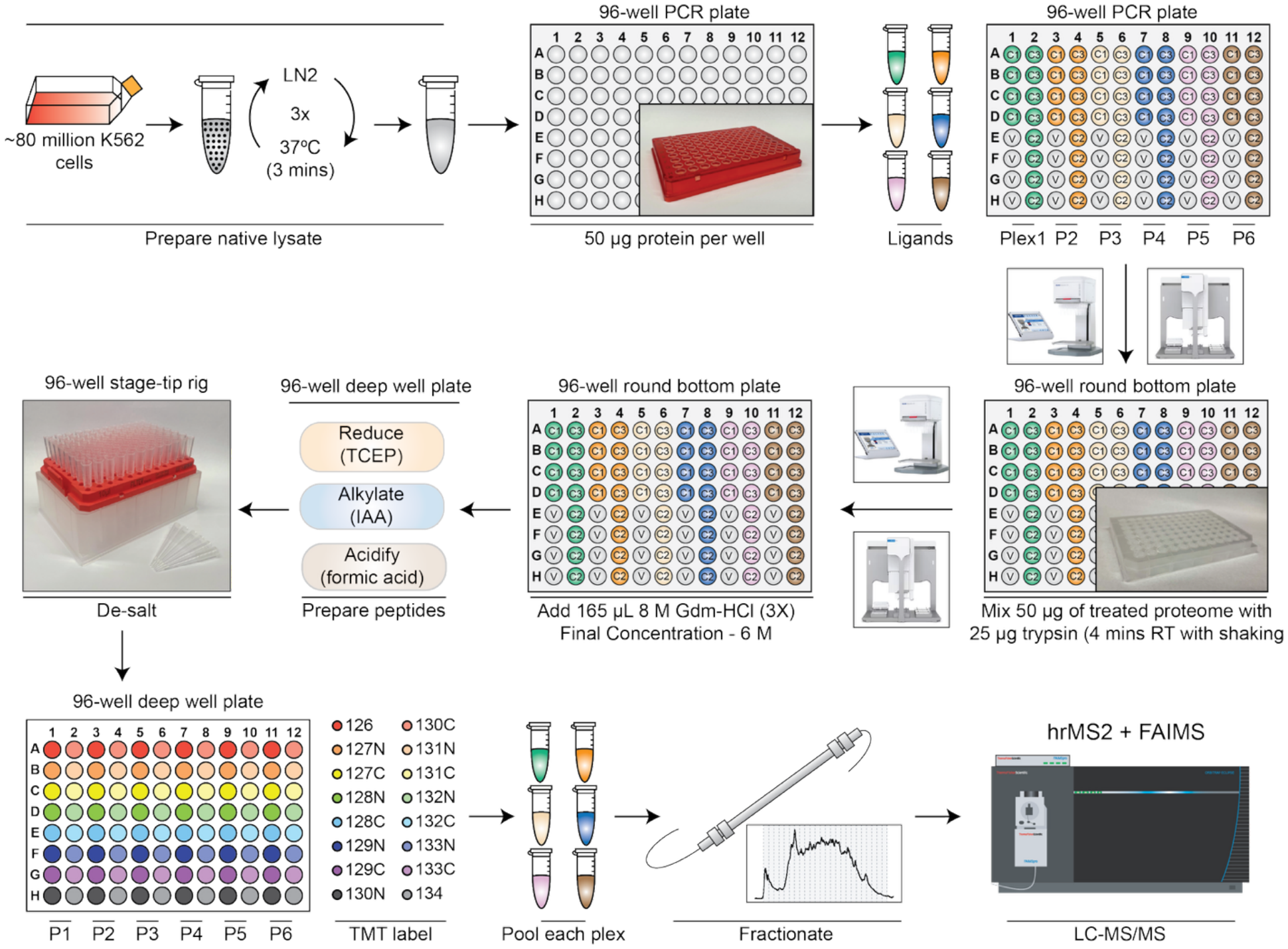
A high-throughput TMT-based PELSA pipeline for drug-target deconvolution. K562 cells were harvested and stored as 20 million cell pellets. Four 20 million cell pellets were thawed, and each pellet was resuspended in 750 µL lysis buffer (1X PBS pH 7.4, 1 mM MgCl_2_) supplemented with a protease inhibitor cocktail. Proteomes were extracted using three rounds of freezing and thawing. Cell suspensions were frozen in liquid nitrogen and then thawed on a thermal mixer (37°C, 1000 rpm, 3 minutes). After the final thaw, the suspensions were centrifuged (20,000 xg, 10 minutes, 4°C) to remove insoluble material. Each native lysate was pooled, and the protein concentration was measured using a BCA assay (Pierce). The lysate was diluted to 2 mg/mL using lysis buffer. Compound stocks (10 mM in DMSO) were diluted to a 2X concentration (e.g., 200 nM, 2 µM, or 20 µM for 3-dose experiments) in lysis buffer. 50 µL of each 2X treatment buffer was added to the appropriate well of the 96-well PCR plate. 50 µL of native lysate (2 mg/mL) was added to each well to give a final volume of 100 µL (1 mg/mL protein, 1X compound). The plate was incubated for 20 minutes at room temperature with gentle shaking. 50 µL (50 µg protein) of each treated sample was transferred to a 96-well round bottom plate that was pre-loaded with 25 µg (5 µL at 5 µg/µL) trypsin (Sigma, T1426) using an Agilent Bravo liquid handler. The plate was removed from the Bravo and allowed to incubate at room temperature for 4 minutes with gentle shaking. The plate was then returned to the Bravo and 165 µL of 8 M guanidinium-HCl (in 200 mM EPPS pH 8.5) was added to each well and mixed by pipetting up and down. The quenched samples were transferred to a 96-well deep well plate and reduced with 5 mM tris(2-carboxyethyl)phosphine hydrochloride) for 10 minutes. Iodoacetamide was then added to a final concentration of 10 mM and allowed to incubate in the dark for 20 minutes. Each well was then acidified with 10% formic acid and de-salted using a 96-well stage tip rig fitted with Empore 6100 C18-HD Stage Tips (CDS; 6-layer; 70-2019-1010-9EA). De-salted peptides were eluted in 70% acetonitrile with 1% formic acid and dried to completion. Peptides were solubilized in 50 µL TMT labeling buffer (200 mM EPPS pH 8.5 with 33% anhydrous acetonitrile). 100 µg of each TMTpro reagent was added to the appropriate well. Samples were allowed to incubate for 90 minutes at room temperature with gentle shaking. Following confirmation of satisfactory labeling (>97%), each sample was quenched by adding hydroxylamine to a final concentration of 0.3%. Labeled peptides from each well were pooled into a single sample. Acetonitrile was removed by vacuum centrifugation and acidified with formic acid. The pooled samples were de-salted using 50 mg Sep-Pak (Waters; WAT054960). Labeled peptides were eluted in 70% acetonitrile with 1% formic acid and dried to completion. The dry peptides were solubilized in 10 mM ammonium bicarbonate with 5% acetonitrile and separated into 96 fractions by basic reversed-phase high-performance liquid chromatography. The 96 fractions were compressed into 12-24 fractions and analyzed by LC-MS/MS on an Orbitrap Eclipse or Orbitrap Astral mass spectrometer with a FAIMS device enabled.

**Supplemental Figure 2.**
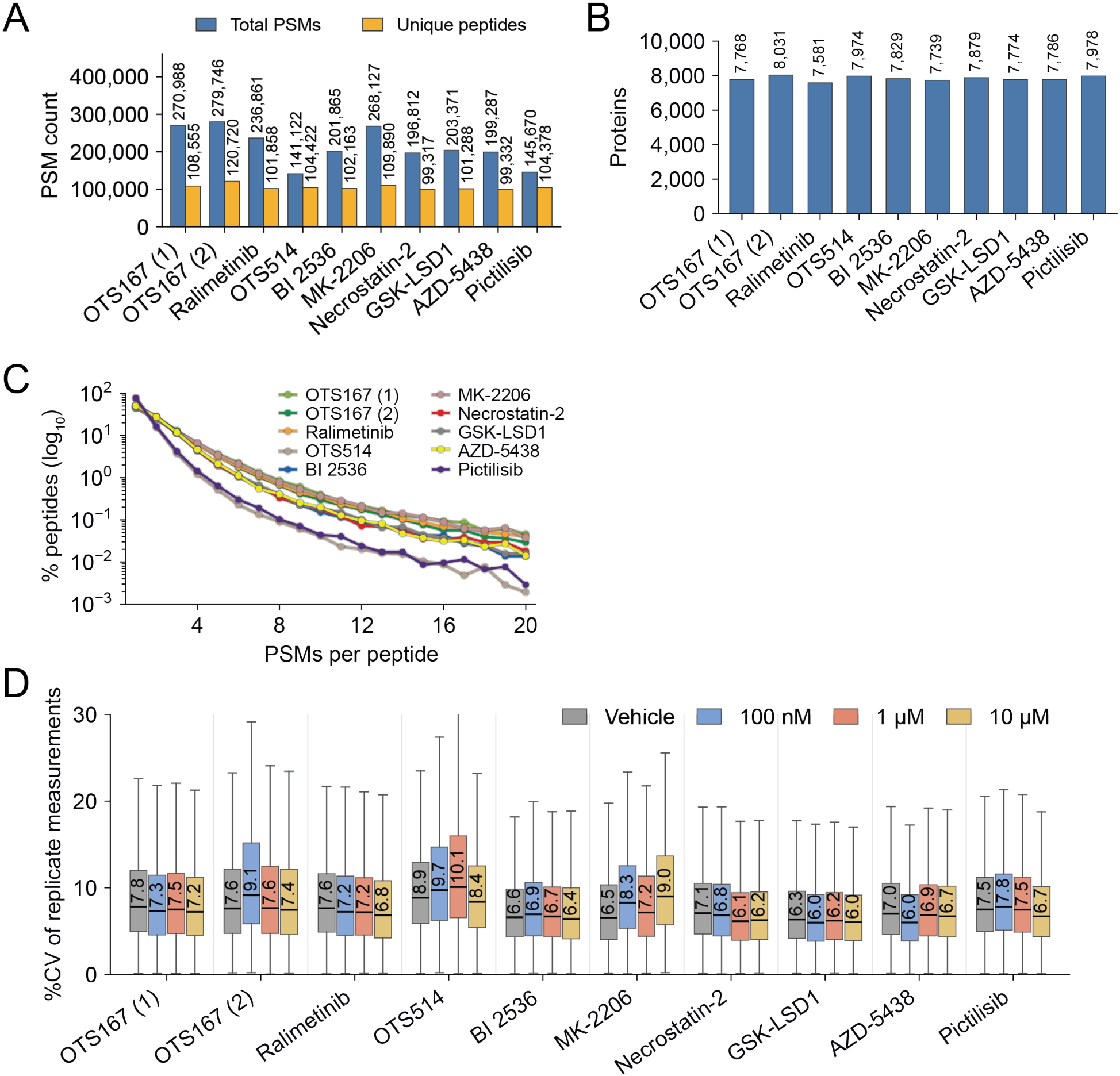
A high-throughput TMT-based PELSA pipeline for drug-target deconvolution. A. Total PSMs (blue) and unique peptides (orange) quantified in each of the 10 datasets. B. Total proteins with at least one peptide quantified in each dataset. A protein was counted as one distinct UniProtKB accession after collapsing alternative isoform accessions to their canonical entry (for example, A3KMH1-2 counted together with A3KMH1). C. Distribution of peptide spectral matches (PSMs) for each peptide quantified across all datasets on a log_10_ scale. Axes are truncated at 20 PSMs (0.04-0.46% of peptides per dataset exceed 20 PSMs). D. Distribution of %CVs for each dose in each dataset. Median %CV is reported in each box. The outliers (3.3-8% of peptides per dataset) are not plotted.

**Supplemental Figure 3.**
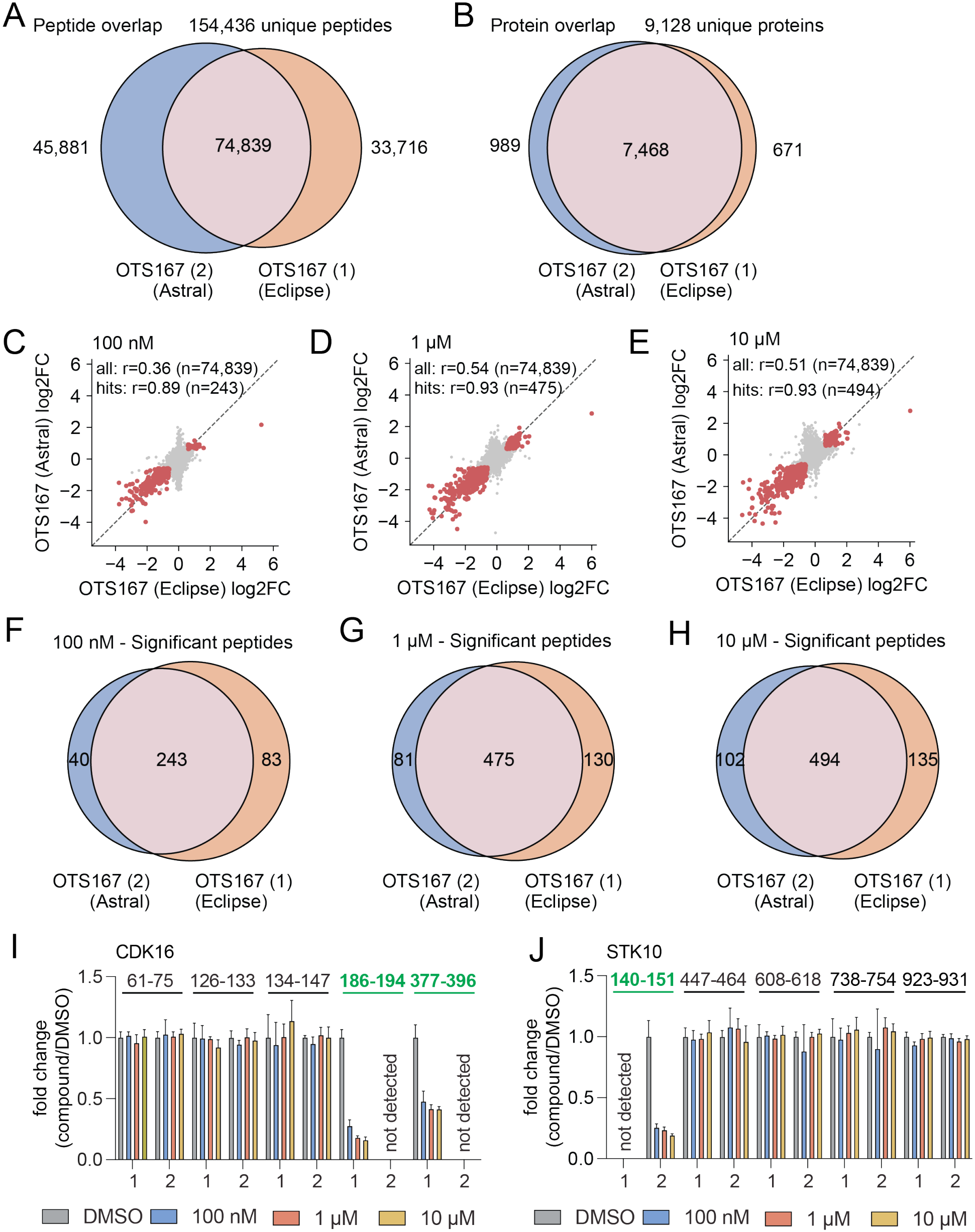
A high-throughput TMT-based PELSA pipeline for drug-target deconvolution. A-B. Area-proportional Venn diagrams representing the overlap of peptides (A) and proteins (B) quantified in each OTS167 replicate experiment (OTS167 [1] – Eclipse; OTS167 [2] – Astral). C-E. Correlation of log_2_ fold change measurements made across each replicate OTS167 dataset at 100 nM (C), 1 µM (D), and 10 µM (E). Peptides that were significantly altered in both datasets are represented by red points. All other peptides are represented by gray points. A Pearson correlation coefficient is reported for all peptides (74,839) and peptides that are significantly altered at each dose in both treatments (100 nM – 243; 1 µM – 475; and 10 µM – 494). F-H. Overlap of significantly altered peptides in each OTS167 dataset at 100 nM (F), 1 µM (G), and 10 µM (H). Overlap is derived from the 74,839 peptides that were quantified in both datasets. I-J. Abundance of selected peptides mapping to CDK16 (I) and STK10 (J) in each OTS167 dataset at each treatment dose. Peptides mapping to a protein kinase domain are represented by green numbers. Peptides that were not detected in either dataset are indicated. Error bars represent standard deviation.

**Supplemental Figure 4.**
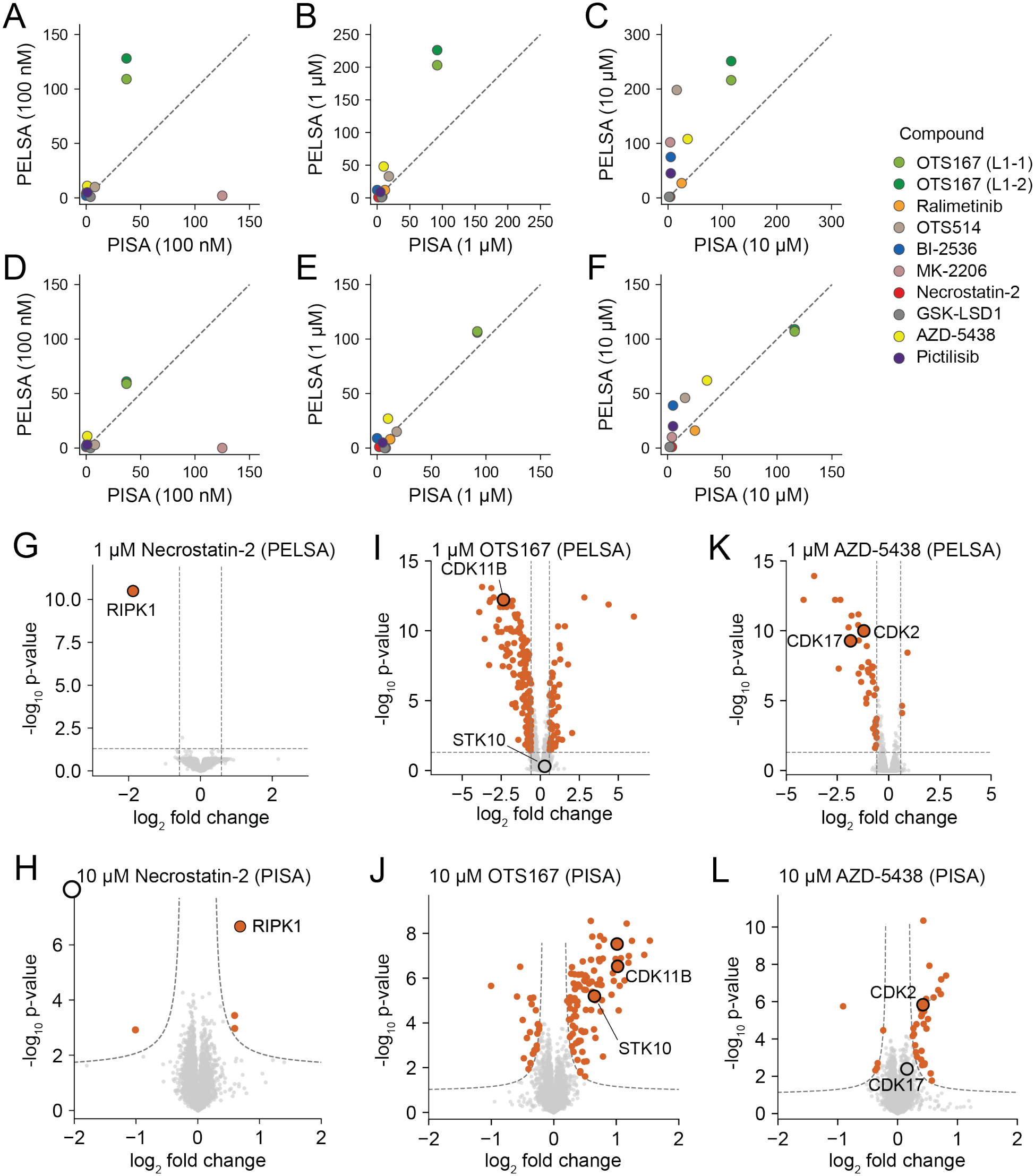
Comparing PELSA with PISA in the context of drug-target deconvolution. A-F. Scatter plots representing the total number of significant protein-level hits as determined by PELSA (y-axis) or PISA (x-axis) at each common dose. For PELSA, protein-level hits required at least one (A-C) or two (D-F) significantly altered peptide(s). G, I, K. Volcano plots reporting the significant protein-level hits for PELSA after treatment with 1 µM Necrostatin-2 (G), OTS167 (I), or AZD-5438 (K). Each point represents the peptide from each protein with the smallest adjusted p-value. Orange points represent significant protein-level hits. H, J, L. Volcano plots reporting the significant protein-level hits for PISA after treatment with 10 µM Necrostatin-2 (H), OTS167 (J), or AZD-5438 (L).

**Supplemental Figure 5.**
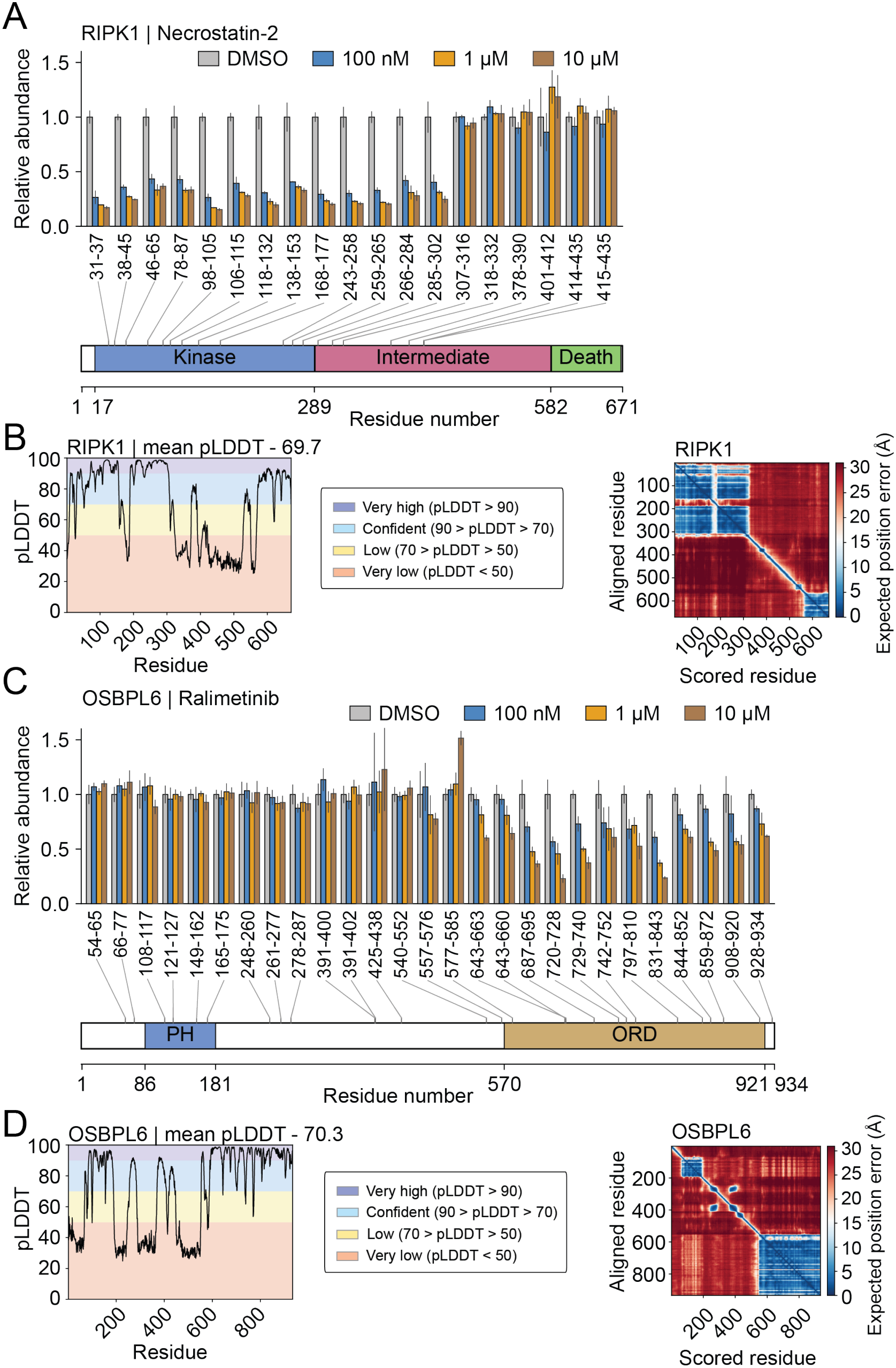
Using SL-TMT-PELSA to localize the site of compound binding. A. Bar graph plotting the abundance of each RIPK1 peptide after treatment with each dose of Necrostatin-2. Lines indicate the position of each peptide in the context of the protein’s primary sequence. Each bar represents the mean of four replicate ratios. Error bars represent the standard deviation. B. pLDDT and predicted alignment error (PAE) plots corresponding to the RIPK1 AlphaFold2^37,89^ prediction. C. Bar graph plotting the abundance of each OSBPL6 peptide after treatment with each dose of Ralimetinib. Lines indicate the position of each peptide in the context of the protein’s primary sequence. The ORD is defined as Pfam PF01237 (via InterPro).^51,52^ Each bar represents the mean of four replicate ratios. Error bars represent the standard deviation. D. pLDDT and predicted alignment error (PAE) plots corresponding to the OSBPL6 AlphaFold2^37,89^ prediction.

**Supplemental Figure 6.**
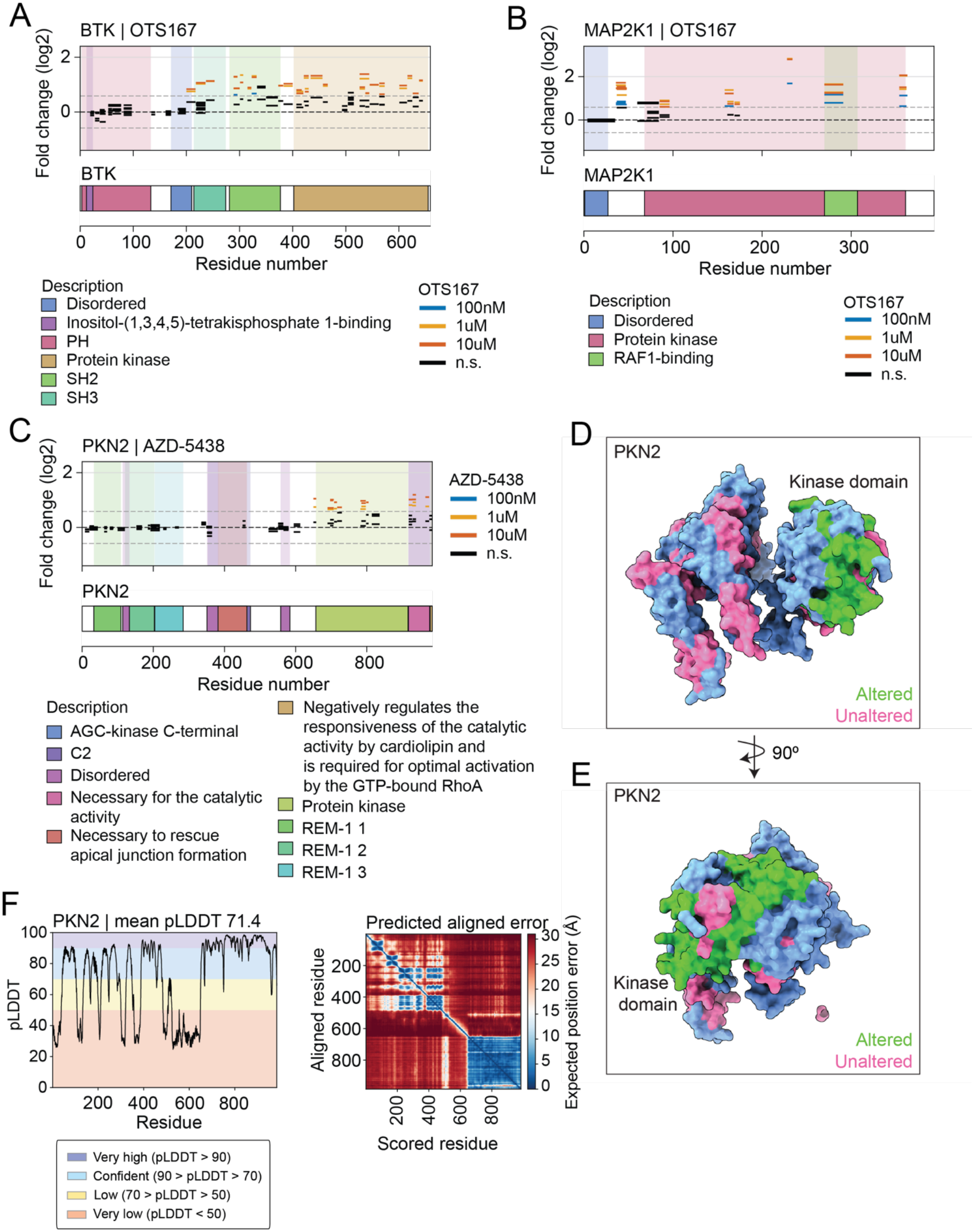
Using SL-TMT-PELSA to localize the site of compound binding. A-C. Linear model of BTK (A), MAP2K1 (B), and PKN2 (C). Each line in the upper panel represents the position of a quantified peptide in the context of the primary sequence (x-axis). The position of each line on the y-axis denotes its log_2_ fold change after treatment with each dose of OTS167 (A and B) or AZD-5438 (C). Peptides are colored according to significance. D and E. Molecular surface representation of a three-dimensional model of PKN2 determined using AlphaFold2.^37,89^ Peptides that were quantified using PELSA are indicated in green (significantly altered at each dose of AZD-5438) or pink (not significantly altered at any dose). Blue stretches represent regions of the protein with no quantified peptides. The model only contains regions of the prediction with a pLDDT > 50. F. pLDDT and predicted alignment error (PAE) plots corresponding to the PKN2 AlphaFold2 prediction.^37,89^

**Supplemental Figure 7.**
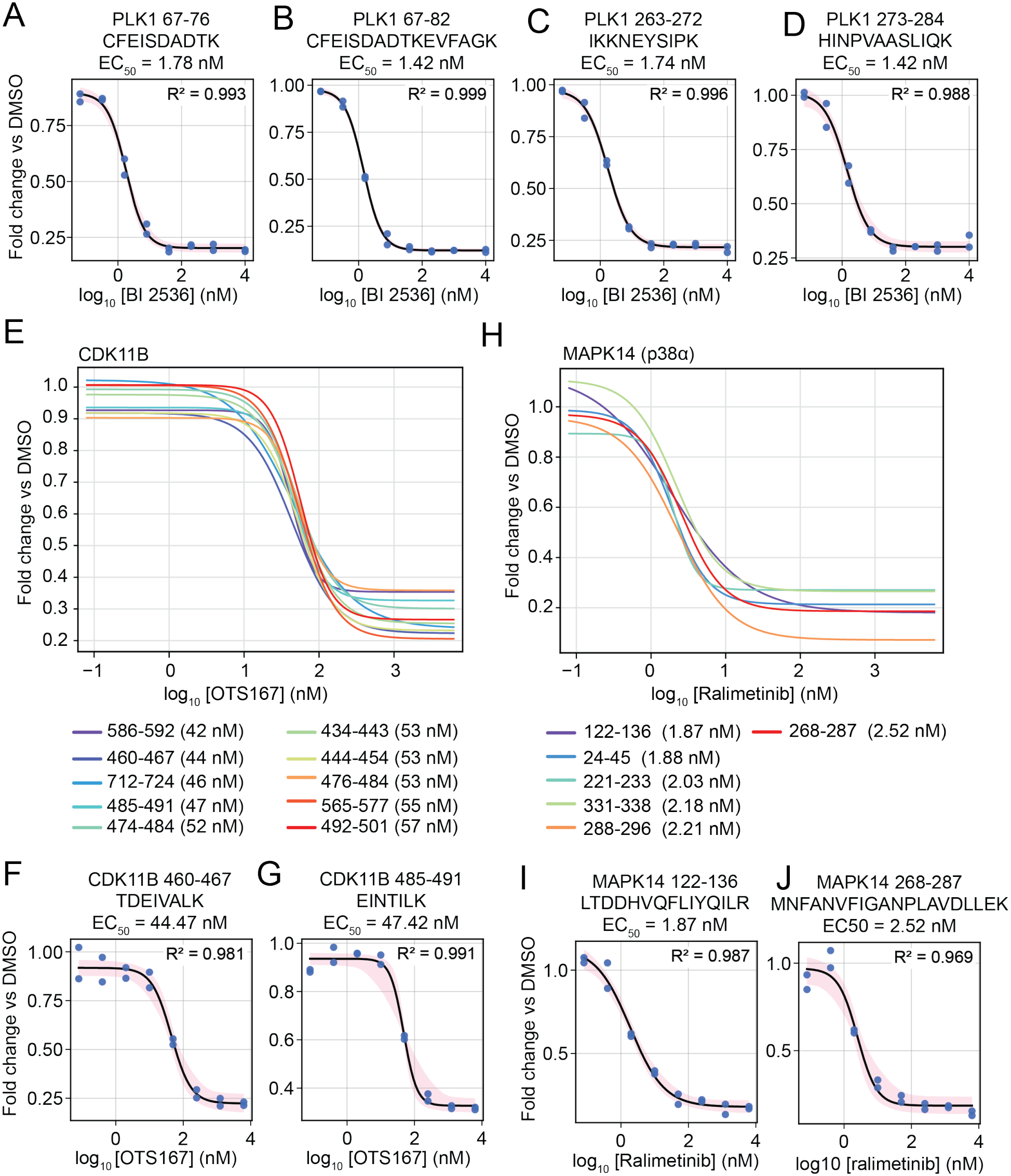
Using SL-TMT-PELSA to assess apparent compound binding affinity. A-D. Selected PLK1 peptide dose response to BI 2536 treatment. Each curve is one peptide’s four-parameter logistic (4PL) fit. Each point is shown in blue. The black line represents the 4PL fit. The pink shaded band represents the 95% confidence interval. E. CDK11B peptide dose response to OTS167 treatment. Each curve is one peptide’s four-parameter logistic (4PL) fit. The 10 peptides that are shown are those reaching an R^2^ > 0.95. The DMSO anchor (gray) was plotted one log below the lowest dose. F-G. Selected CDK11B peptide dose response to OTS167 treatment. Each curve is one peptide’s four-parameter logistic (4PL) fit. Each point is shown in blue. The black line represents the 4PL fit. The pink shaded band represents the 95% confidence interval. H. p38*α* (MAPK14) peptide dose response to Ralimetinib treatment. Each curve is one peptide’s four-parameter logistic (4PL) fit. The 6 peptides that are shown are those reaching an R^2^ > 0.95. The DMSO anchor (gray) was plotted one log below the lowest dose. I-J. Selected p38*α* (MAPK14) peptide dose response to Ralimetinib treatment. Each curve is one peptide’s four-parameter logistic (4PL) fit. Each point is shown in blue. The black line represents the 4PL fit. The pink shaded band represents the 95% confidence interval.

**Supplemental Figure 8.**
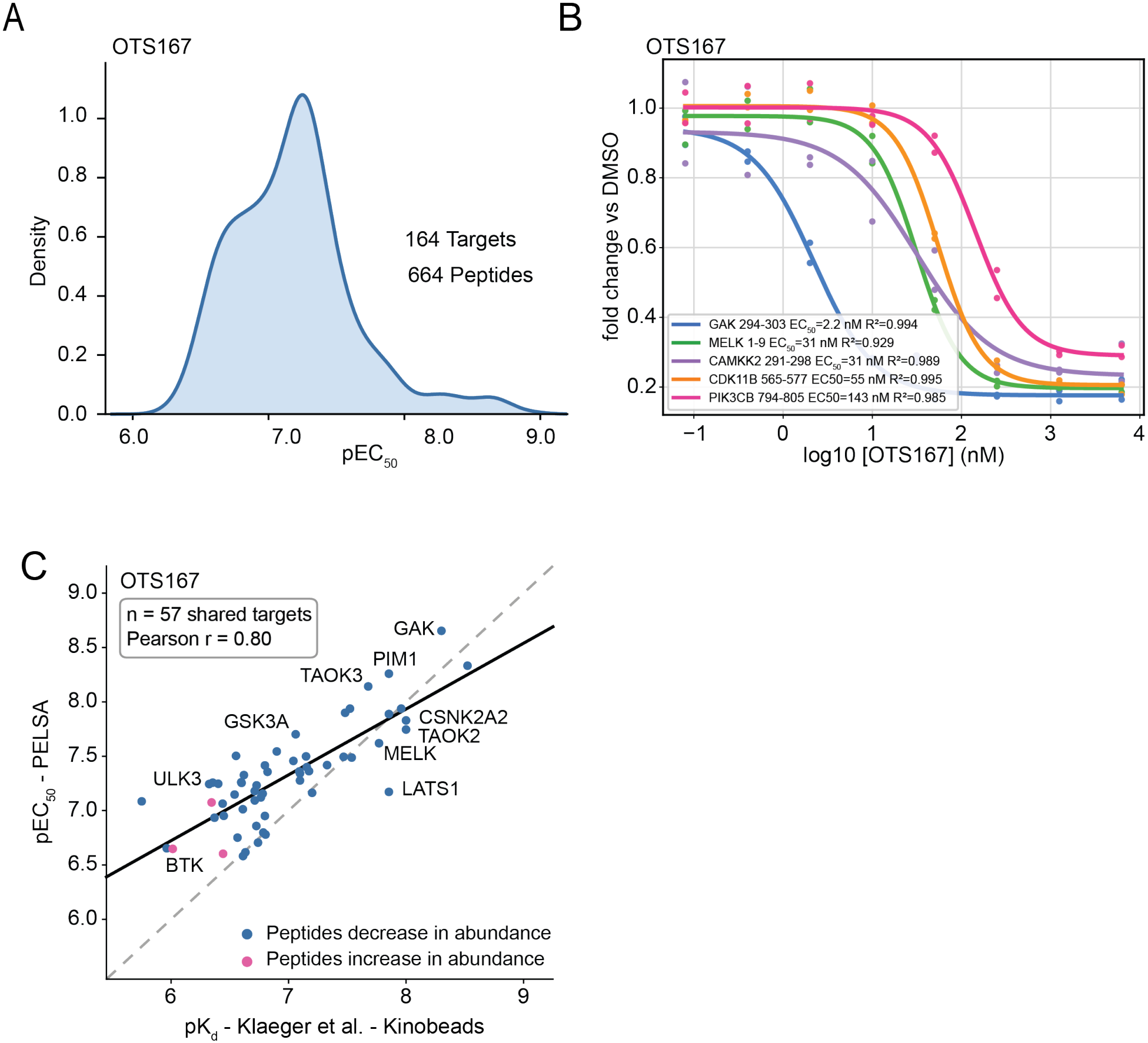
Using SL-TMT-PELSA to assess apparent compound binding affinity. A. Distribution of pEC_50_ values for 164 OTS167 targets. B. Dose-response for five selected OTS167 targets. C. Correlation of SL-TMT-PELSA pEC_50_ assignments against kinobeads pK_d_ (Klaeger et al. 2017; CHEMBL3688339) in response to OTS167.^45,57^ PELSA pEC_50_ assignments represent the protein-level median over each gene’s confident peptides (R^2^ > 0.9).

**Supplemental Figure 9.**
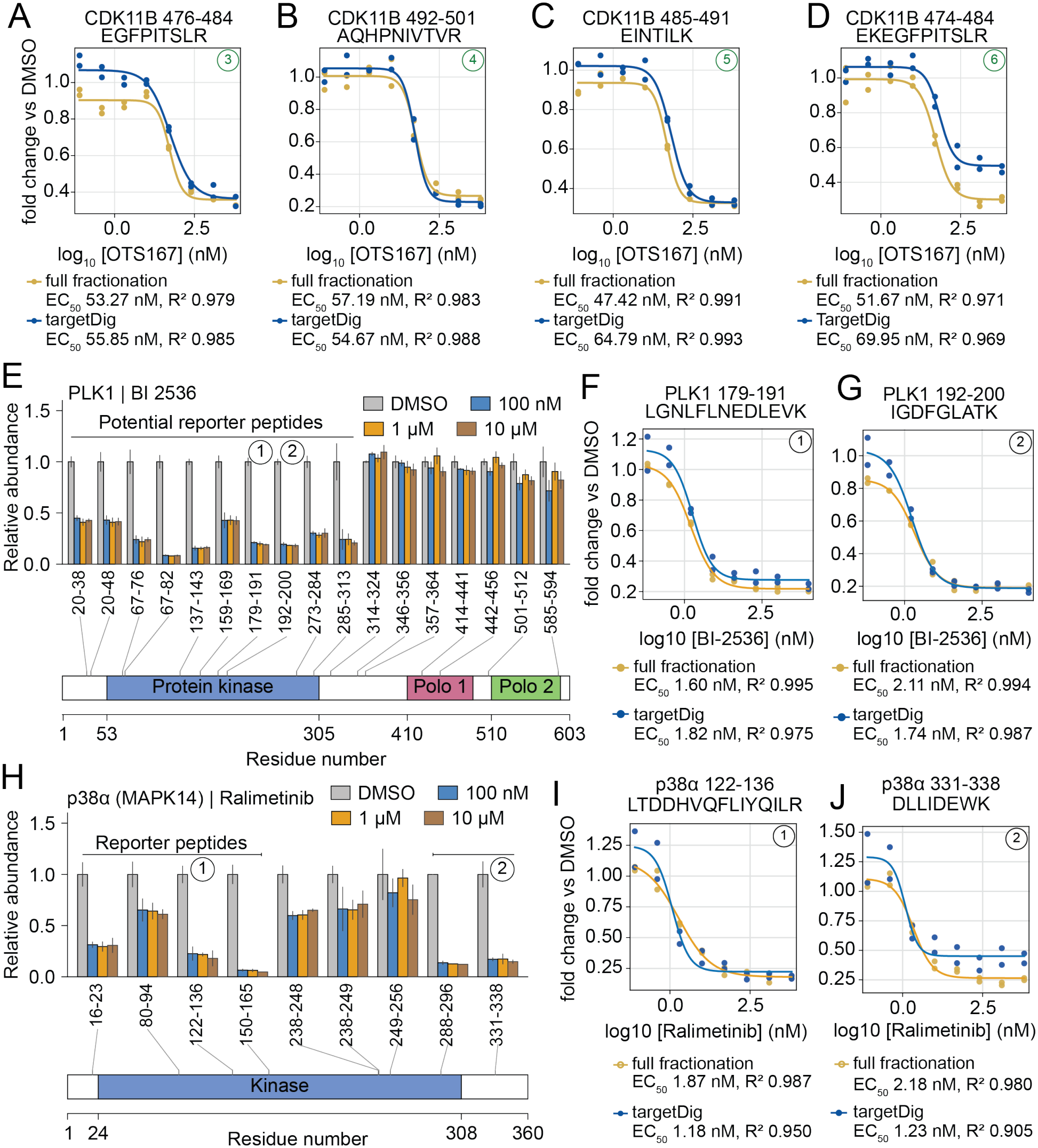
targetDig combines SL-TMT-PELSA with GoDig as a strategy for discovering and validating protein-ligand interactions. A-D. Dose-response for CDK11B 476-484 (A), 492-501 (B), 485-491 (C), and 474-484 (D) in the fully fractionated dose-response experiment (gold) and the targetDig experiment (blue). Lines represent the 4PL fits. Green numbers correspond to reporter peptides highlighted in Figure 5F. E. PLK1 peptide response to BI 2536 in the three-dose discovery run. Bars are mean relative abundance against the vehicle channels. Error bars represent the standard deviation across replicates. 17 of the 30 PLK1 peptides quantified in the run are shown. The tracks below each peptide indicate their position in the primary sequence. The circled numbers represent reporter peptides that were targeted in the validation run. F-G. Dose-response for PLK1 179-191 (F) and 192-200 (G) in the fully fractionated dose-response experiment (gold) and the targetDig experiment (blue). Lines represent the 4PL fits. H. p38*α* (MAPK14) peptide response to Ralimetinib in the three-dose discovery run. Bars are mean relative abundance against the vehicle channels. Error bars represent the standard deviation across replicates. 9 of the 11 p38*α* (MAPK14) peptides quantified in the run are shown. The tracks below each peptide indicate their position in the primary sequence. The circled numbers represent reporter peptides that were targeted in the validation run. I-J. Dose-response for p38*α* (MAPK14) 122-136 (I) and 331-338 (J) in the fully fractionated dose-response experiment (gold) and the targetDig experiment (blue). Lines represent the 4PL fits.

**Supplemental Figure 10.**
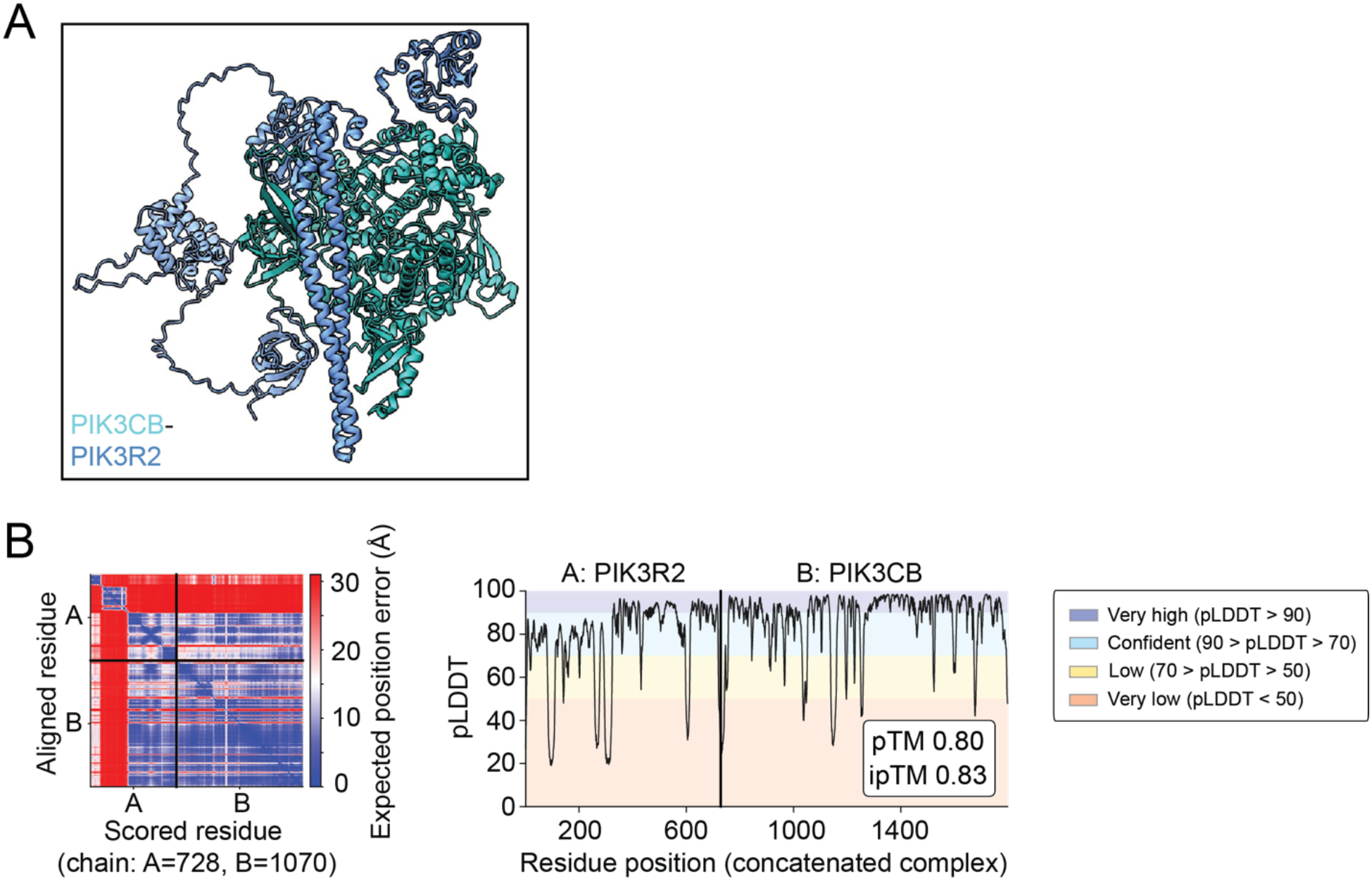
SL-TMT-PELSA reveals dynamics associated with protein-protein interactions in response to ligand binding. A. Structural prediction of the PIK3CB-PIK3R2 complex generated using AlphaFold2. B. pLDDT and predicted alignment error (PAE) plots corresponding to the PIK3CB-PIK3R2 AlphaFold2 prediction.

**Supplemental Figure 11.**
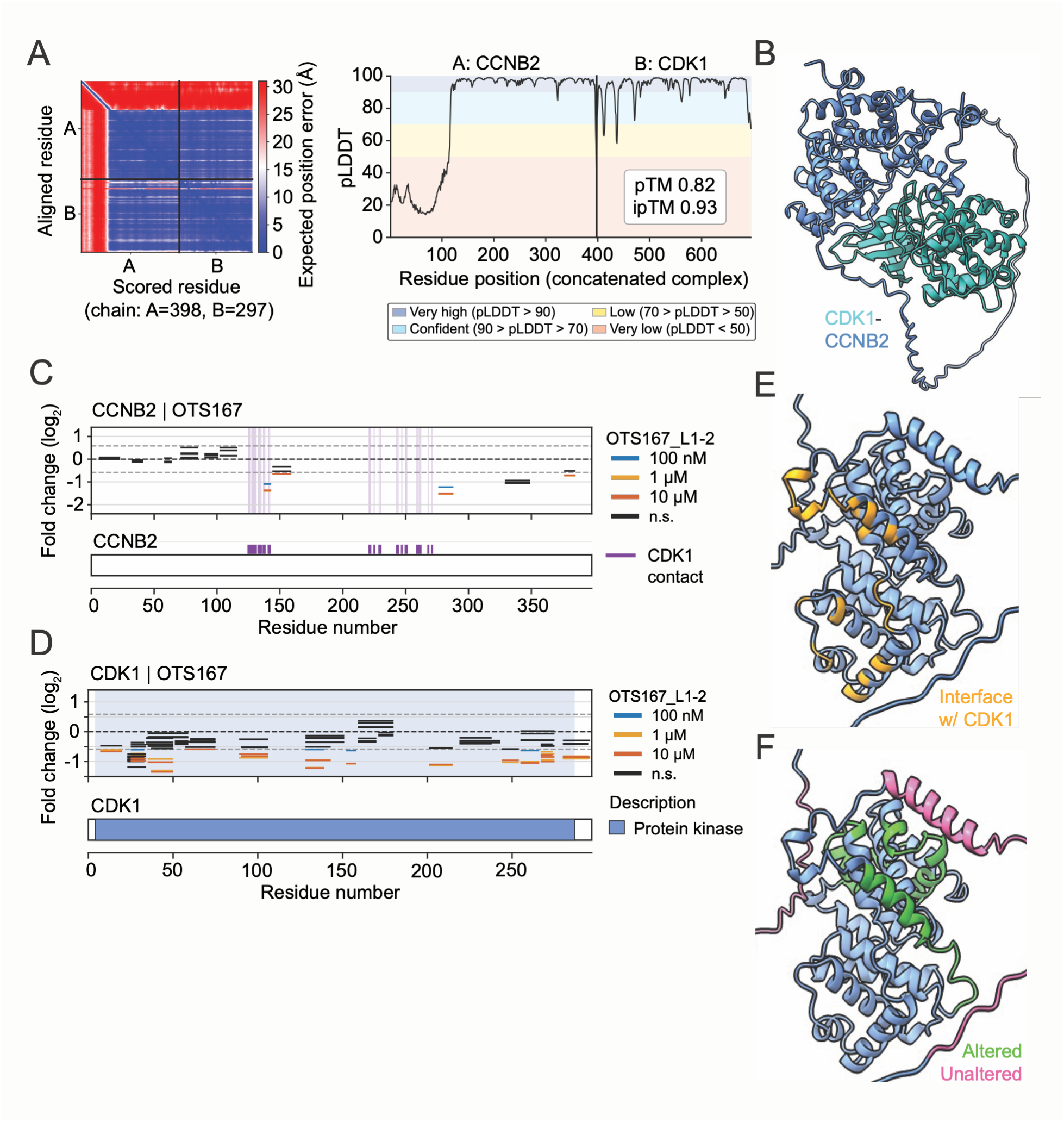
SL-TMT-PELSA reveals dynamics associated with protein-protein interactions in response to ligand binding. A. pLDDT and predicted alignment error (PAE) plots corresponding to the CDK1-CCNB2 AlphaFold2 prediction. B. Structural prediction of the CDK1-CCNB2 complex generated using AlphaFold2. C. Linear model of CCNB2. Each line in the upper panels represents the position of a quantified peptide in the context of the primary sequence (x-axis). The position of each line on the y-axis denotes its log_2_ fold change after treatment with each dose of OTS167. Peptides are colored according to significance. D. Linear model of CDK1. Each line in the upper panels represents the position of a quantified peptide in the context of the primary sequence (x-axis). The position of each line on the y-axis denotes its log_2_ fold change after treatment with each dose of OTS167. Peptides are colored according to significance. E. Structure of CCNB2 (AlphaFold 2 prediction)^89^ highlighting the protein-protein interface with CDK1. F. PELSA-responsive peptides mapped onto the predicted CCNB2 structure (AlphaFold 2 prediction).^89^

## References

1. Bantscheff, M., Eberhard, D., Abraham, Y., Bastuck, S., Boesche, M., Hobson, S., Mathieson, T., Perrin, J., Raida, M., Rau, C., et al. (2007). Quantitative chemical proteomics reveals mechanisms of action of clinical ABL kinase inhibitors. Nat Biotechnol 25, 1035–1044. 10.1038/nbt1328.

2. Martinez Molina, D., Jafari, R., Ignatushchenko, M., Seki, T., Larsson, E.A., Dan, C., Sreekumar, L., Cao, Y., and Nordlund, P. (2013). Monitoring drug target engagement in cells and tissues using the cellular thermal shift assay. Science 341, 84–87. 10.1126/science.1233606.

3. Feng, Y., De Franceschi, G., Kahraman, A., Soste, M., Melnik, A., Boersema, P.J., de Laureto, P.P., Nikolaev, Y., Oliveira, A.P., and Picotti, P. (2014). Global analysis of protein structural changes in complex proteomes. Nat Biotechnol 32, 1036–1044. 10.1038/nbt.2999.

4. Savitski, M.M., Reinhard, F.B.M., Franken, H., Werner, T., Savitski, M.F., Eberhard, D., Molina, D.M., Jafari, R., Dovega, R.B., Klaeger, S., and et al. (2014). Tracking cancer drugs in living cells by thermal profiling of the proteome. Science 346, 1255784. 10.1126/science.1255784.

5. Gaetani, M., Sabatier, P., Saei, A.A., Beusch, C.M., Yang, Z., Lundström, S.L., and Zubarev, R.A. (2019). Proteome Integral Solubility Alteration: A High-Throughput Proteomics Assay for Target Deconvolution. Journal of Proteome Research 18, 4027– 4037. 10.1021/acs.jproteome.9b00500.

6. Van Vranken, J.G., Li, J., Mitchell, D.C., Navarrete-Perea, J., and Gygi, S.P. (2021). Assessing target engagement using proteome-wide solvent shift assays. eLife 10, e70784. 10.7554/eLife.70784.

7. Piazza, I., Kochanowski, K., Cappelletti, V., Fuhrer, T., Noor, E., Sauer, U., and Picotti, P. (2018). A Map of Protein-Metabolite Interactions Reveals Principles of Chemical Communication. Cell 172, 358–372.e323. 10.1016/j.cell.2017.12.006.

8. Mateus, A., Kurzawa, N., Becher, I., Sridharan, S., Helm, D., Stein, F., Typas, A., and Savitski, M.M. (2020). Thermal proteome profiling for interrogating protein interactions. Mol Syst Biol 16, e9232. 10.15252/msb.20199232.

9. Li, K., Chen, S., Wang, K., Wang, Y., Xue, L., Ye, Y., Fang, Z., Lyu, J., Zhu, H., Li, Y., et al. (2025). A peptide-centric local stability assay enables proteome-scale identification of the protein targets and binding regions of diverse ligands. Nat Methods 22, 278–282. 10.1038/s41592-024-02553-7.

10. Li, K., Potel, C.M., Becher, I., Hüttmann, N., Garrido-Rodriguez, M., Schwarz, J., Burtscher, M.L., and Savitski, M.M. (2026). High-throughput peptide-centric local stability assay extends protein–ligand identification to membrane proteins, tissues and bacteria. Nature Structural & Molecular Biology 33, 184–192. 10.1038/s41594-025-01699-y.

11. Zhang, X., Gharibi, H., Sokolova, B., Meng, Z., Lyu, H., Saei, A.A., Gaetani, M., and Zubarev, R.A. (2026). High-Ratio Partial Proteolysis with Carrier Proteome (HOLSER) Enables Global Structure Profiling and Site-Resolved Elucidation of Ligand–Protein Interactions. Analytical Chemistry 98, 23939–23948. 10.1021/acs.analchem.6c04688.

12. Li, Y., Yu, D., Zhu, H., Mei, S., Wang, Y., Zhou, J., Ye, Y., Li, K., Ruan, C., Lai, W., et al. (2026). 2D-PELSA maps multidimensional target landscapes and reveals E2-GPX4 engagement associated with ferroptosis. Nat Commun 17. 10.1038/s41467-026-78546-1.

13. Gillet, L.C., Navarro, P., Tate, S., Rost, H., Selevsek, N., Reiter, L., Bonner, R., and Aebersold, R. (2012). Targeted data extraction of the MS/MS spectra generated by data-independent acquisition: a new concept for consistent and accurate proteome analysis. Mol Cell Proteomics 11, O111.016717. 10.1074/mcp.O111.016717.

14. Bruderer, R., Bernhardt, O.M., Gandhi, T., Miladinovic, S.M., Cheng, L.Y., Messner, S., Ehrenberger, T., Zanotelli, V., Butscheid, Y., Escher, C., et al. (2015). Extending the limits of quantitative proteome profiling with data-independent acquisition and application to acetaminophen-treated three-dimensional liver microtissues. Mol Cell Proteomics 14, 1400–1410. 10.1074/mcp.M114.044305.

15. Xue, L., Wang, X., Yang, H., Zhou, J., Zhu, H., Shen, J., Gao, W., Tian, R., Wang, Y., and Ye, M. (2026). AutoPELSA: An Automated Sample Preparation System for Proteome-Wide Identification of Target Proteins of Diverse Ligands. Anal Chem 98, 20034–20042. 10.1021/acs.analchem.6c00180.

16. Guzman, U.H., Martinez-Val, A., Ye, Z., Damoc, E., Arrey, T.N., Pashkova, A., Renuse, S., Denisov, E., Petzoldt, J., Peterson, A.C., et al. (2024). Ultra-fast label-free quantification and comprehensive proteome coverage with narrow-window data-independent acquisition. Nat Biotechnol 42, 1855–1866. 10.1038/s41587-023-02099-7.

17. Li, J., Van Vranken, J.G., Pontano Vaites, L., Schweppe, D.K., Huttlin, E.L., Etienne, C., Nandhikonda, P., Viner, R., Robitaille, A.M., Thompson, A.H., and, et al. (2020). TMTpro reagents: a set of isobaric labeling mass tags enables simultaneous proteome-wide measurements across 16 samples. Nature Methods 17, 399–404. 10.1038/s41592-020-0781-4.

18. Li, J., Cai, Z., Bomgarden, R.D., Pike, I., Kuhn, K., Rogers, J.C., Roberts, T.M., Gygi, S.P., and Paulo, J.A. (2021). TMTpro-18plex: The Expanded and Complete Set of TMTpro Reagents for Sample Multiplexing. J Proteome Res 20, 2964–2972. 10.1021/acs.jproteome.1c00168.

19. Navarrete-Perea, J., Yu, Q., Gygi, S.P., and Paulo, J.A. (2018). Streamlined Tandem Mass Tag (SL-TMT) Protocol: An Efficient Strategy for Quantitative (Phospho)proteome Profiling Using Tandem Mass Tag-Synchronous Precursor Selection-MS3. J Proteome Res 17, 2226–2236. 10.1021/acs.jproteome.8b00217.

20. Schweppe, D.K., Prasad, S., Belford, M.W., Navarrete-Perea, J., Bailey, D.J., Huguet, R., Jedrychowski, M.P., Rad, R., McAlister, G., Abbatiello, S.E., et al. (2019). Characterization and Optimization of Multiplexed Quantitative Analyses Using High-Field Asymmetric-Waveform Ion Mobility Mass Spectrometry. Anal Chem 91, 4010–4016. 10.1021/acs.analchem.8b05399.

21. Heil, L.R., Damoc, E., Arrey, T.N., Pashkova, A., Denisov, E., Petzoldt, J., Peterson, A.C., Hsu, C., Searle, B.C., Shulman, N., et al. (2023). Evaluating the Performance of the Astral Mass Analyzer for Quantitative Proteomics Using Data-Independent Acquisition. J Proteome Res 22, 3290–3300. 10.1021/acs.jproteome.3c00357.

22. Chung, S., Suzuki, H., Miyamoto, T., Takamatsu, N., Tatsuguchi, A., Ueda, K., Kijima, K., Nakamura, Y., and Matsuo, Y. (2012). Development of an orally-administrative MELK-targeting inhibitor that suppresses the growth of various types of human cancer. Oncotarget 3, 1629–1640. 10.18632/oncotarget.790.

23. Campbell, R.M., Anderson, B.D., Brooks, N.A., Brooks, H.B., Chan, E.M., De Dios, A., Gilmour, R., Graff, J.R., Jambrina, E., Mader, M., et al. (2014). Characterization of LY2228820 dimesylate, a potent and selective inhibitor of p38 MAPK with antitumor activity. Mol Cancer Ther 13, 364–374. 10.1158/1535-7163.Mct-13-0513.

24. Matsuo, Y., Park, J.H., Miyamoto, T., Yamamoto, S., Hisada, S., Alachkar, H., and Nakamura, Y. (2014). TOPK inhibitor induces complete tumor regression in xenograft models of human cancer through inhibition of cytokinesis. Sci Transl Med 6, 259ra145. 10.1126/scitranslmed.3010277.

25. Steegmaier, M., Hoffmann, M., Baum, A., Lenart, P., Petronczki, M., Krssak, M., Gurtler, U., Garin-Chesa, P., Lieb, S., Quant, J., et al. (2007). BI 2536, a potent and selective inhibitor of polo-like kinase 1, inhibits tumor growth in vivo. Curr Biol 17, 316–322. 10.1016/j.cub.2006.12.037.

26. Byth, K.F., Thomas, A., Hughes, G., Forder, C., McGregor, A., Geh, C., Oakes, S., Green, C., Walker, M., Newcombe, N., et al. (2009). AZD5438, a potent oral inhibitor of cyclin-dependent kinases 1, 2, and 9, leads to pharmacodynamic changes and potent antitumor effects in human tumor xenografts. Mol Cancer Ther 8, 1856–1866. 10.1158/1535-7163.Mct-08-0836.

27. Folkes, A.J., Ahmadi, K., Alderton, W.K., Alix, S., Baker, S.J., Box, G., Chuckowree, I.S., Clarke, P.A., Depledge, P., Eccles, S.A., et al. (2008). The identification of 2-(1H-indazol-4-yl)-6-(4-methanesulfonyl-piperazin-1-ylmethyl)-4-morpholin-4-yl-thieno[3,2-d]pyrimidine (GDC-0941) as a potent, selective, orally bioavailable inhibitor of class I PI3 kinase for the treatment of cancer. J Med Chem 51, 5522–5532. 10.1021/jm800295d.

28. Degterev, A., Hitomi, J., Germscheid, M., Ch’en, I.L., Korkina, O., Teng, X., Abbott, D., Cuny, G.D., Yuan, C., Wagner, G., et al. (2008). Identification of RIP1 kinase as a specific cellular target of necrostatins. Nat Chem Biol 4, 313–321. 10.1038/nchembio.83.

29. Hirai, H., Sootome, H., Nakatsuru, Y., Miyama, K., Taguchi, S., Tsujioka, K., Ueno, Y., Hatch, H., Majumder, P.K., Pan, B.S., and Kotani, H. (2010). MK-2206, an allosteric Akt inhibitor, enhances antitumor efficacy by standard chemotherapeutic agents or molecular targeted drugs in vitro and in vivo. Mol Cancer Ther 9, 1956–1967. 10.1158/1535-7163.Mct-09-1012.

30. Mohammad, H.P., Smitheman, K.N., Kamat, C.D., Soong, D., Federowicz, K.E., Van Aller, G.S., Schneck, J.L., Carson, J.D., Liu, Y., Butticello, M., et al. (2015). A DNA Hypomethylation Signature Predicts Antitumor Activity of LSD1 Inhibitors in SCLC. Cancer Cell 28, 57–69. 10.1016/j.ccell.2015.06.002.

31. Ritchie, M.E., Phipson, B., Wu, D., Hu, Y., Law, C.W., Shi, W., and Smyth, G.K. (2015). limma powers differential expression analyses for RNA-sequencing and microarray studies. Nucleic Acids Res 43, e47. 10.1093/nar/gkv007.

32. Benjamini, Y., and Hochberg, Y. (1995). Controlling the False Discovery Rate: A Practical and Powerful Approach to Multiple Testing. Journal of the Royal Statistical Society: Series B (Methodological) 57, 289–300. 10.1111/j.2517-6161.1995.tb02031.x.

33. Chen, E.Y., Tan, C.M., Kou, Y., Duan, Q., Wang, Z., Meirelles, G.V., Clark, N.R., and Ma’ayan, A. (2013). Enrichr: interactive and collaborative HTML5 gene list enrichment analysis tool. BMC Bioinformatics 14, 128. 10.1186/1471-2105-14-128.

34. Kuleshov, M.V., Jones, M.R., Rouillard, A.D., Fernandez, N.F., Duan, Q., Wang, Z., Koplev, S., Jenkins, S.L., Jagodnik, K.M., Lachmann, A., et al. (2016). Enrichr: a comprehensive gene set enrichment analysis web server 2016 update. Nucleic Acids Res 44, W90–97. 10.1093/nar/gkw377.

35. Bertoni, D., Tsenkov, M., Magana, P., Nair, S., Pidruchna, I., Querino Lima Afonso, M., Midlik, A., Paramval, U., Lawal, D., Tanweer, A., et al. (2026). AlphaFold Protein Structure Database 2025: a redesigned interface and updated structural coverage. Nucleic Acids Res 54, D358–d362. 10.1093/nar/gkaf1226.

36. Sehnal, D., Bittrich, S., Deshpande, M., Svobodova, R., Berka, K., Bazgier, V., Velankar, S., Burley, S.K., Koca, J., and Rose, A.S. (2021). Mol* Viewer: modern web app for 3D visualization and analysis of large biomolecular structures. Nucleic Acids Res 49, W431– w437. 10.1093/nar/gkab314.

37. Varadi, M., Bertoni, D., Magana, P., Paramval, U., Pidruchna, I., Radhakrishnan, M., Tsenkov, M., Nair, S., Mirdita, M., Yeo, J., et al. (2024). AlphaFold Protein Structure Database in 2024: providing structure coverage for over 214 million protein sequences. Nucleic Acids Res 52, D368–d375. 10.1093/nar/gkad1011.

38. UniProt: the Universal Protein Knowledgebase in 2025. (2025). Nucleic Acids Res 53, D609–d617. 10.1093/nar/gkae1010.

39. Cheng, J., Novati, G., Pan, J., Bycroft, C., Zemgulyte, A., Applebaum, T., Pritzel, A., Wong, L.H., Zielinski, M., Sargeant, T., et al. (2023). Accurate proteome-wide missense variant effect prediction with AlphaMissense. Science 381, eadg7492. 10.1126/science.adg7492.

40. Krivak, R., and Hoksza, D. (2018). P2Rank: machine learning based tool for rapid and accurate prediction of ligand binding sites from protein structure. J Cheminform 10, 39. 10.1186/s13321-018-0285-8.

41. Krapp, L.F., Abriata, L.A., Cortes Rodriguez, F., and Dal Peraro, M. (2023). PeSTo: parameter-free geometric deep learning for accurate prediction of protein binding interfaces. Nat Commun 14, 2175. 10.1038/s41467-023-37701-8.

42. Passaro, S., Corso, G., Wohlwend, J., Reveiz, M., Thaler, S., Somnath, V.R., Getz, N., Portnoi, T., Roy, J., Stark, H., et al. (2025). Boltz-2: Towards Accurate and Efficient Binding Affinity Prediction. bioRxiv. 10.1101/2025.06.14.659707.

43. Dunbrack, R.L. (2026). ipSAE: What the directionality of predicted aligned error in cofolding models can tell us about scoring diverse molecular complexes. bioRxiv, 10.64898/2026.11.02.763449.

44. Kim, S., Chen, J., Cheng, T., Gindulyte, A., He, J., He, S., Li, Q., Shoemaker, B.A., Thiessen, P.A., Yu, B., et al. (2025). PubChem 2025 update. Nucleic Acids Res 53, D1516–d1525. 10.1093/nar/gkae1059.

45. Zdrazil, B., Felix, E., Hunter, F., Manners, E.J., Blackshaw, J., Corbett, S., de Veij, M., Ioannidis, H., Lopez, D.M., Mosquera, J.F., et al. (2024). The ChEMBL Database in 2023: a drug discovery platform spanning multiple bioactivity data types and time periods. Nucleic Acids Res 52, D1180–d1192. 10.1093/nar/gkad1004.

46. Wei, C.H., Allot, A., Lai, P.T., Leaman, R., Tian, S., Luo, L., Jin, Q., Wang, Z., Chen, Q., and Lu, Z. (2024). PubTator 3.0: an AI-powered literature resource for unlocking biomedical knowledge. Nucleic Acids Res 52, W540–w546. 10.1093/nar/gkae235.

47. Li, J., Van Vranken, J.G., Paulo, J.A., Huttlin, E.L., and Gygi, S.P. (2020). Selection of Heating Temperatures Improves the Sensitivity of the Proteome Integral Solubility Alteration Assay. Journal of Proteome Research 19, 2159–2166. 10.1021/acs.jproteome.0c00063.

48. Van Vranken, J.G., Li, J., Mintseris, J., Wei, T.Y., Sniezek, C.M., Gadzuk-Shea, M., Gygi, S.P., and Schweppe, D.K. (2024). Large-scale characterization of drug mechanism of action using proteome-wide thermal shift assays. eLife 13, e95595. 10.7554/eLife.95595.

49. Xie, T., Peng, W., Liu, Y., Yan, C., Maki, J., Degterev, A., Yuan, J., and Shi, Y. (2013). Structural basis of RIP1 inhibition by necrostatins. Structure 21, 493–499. 10.1016/j.str.2013.01.016.

50. Wu, W.I., Voegtli, W.C., Sturgis, H.L., Dizon, F.P., Vigers, G.P., and Brandhuber, B.J. (2010). Crystal structure of human AKT1 with an allosteric inhibitor reveals a new mode of kinase inhibition. PLoS One 5, e12913. 10.1371/journal.pone.0012913.

51. Mistry, J., Chuguransky, S., Williams, L., Qureshi, M., Salazar, G.A., Sonnhammer, E.L.L., Tosatto, S.C.E., Paladin, L., Raj, S., Richardson, L.J., et al. (2021). Pfam: The protein families database in 2021. Nucleic Acids Res 49, D412–d419. 10.1093/nar/gkaa913.

52. Paysan-Lafosse, T., Blum, M., Chuguransky, S., Grego, T., Pinto, B.L., Salazar, G.A., Bileschi, M.L., Bork, P., Bridge, A., Colwell, L., et al. (2023). InterPro in 2022. Nucleic Acids Res 51, D418–d427. 10.1093/nar/gkac993.

53. Olkkonen, V.M., and Ikonen, E. (2024). Getting to Grips with the Oxysterol-Binding Protein Family -a Forty Year Perspective. Contact (Thousand Oaks) 7, 25152564241273598. 10.1177/25152564241273598.

54. Ciceri, P., Muller, S., O’Mahony, A., Fedorov, O., Filippakopoulos, P., Hunt, J.P., Lasater, E.A., Pallares, G., Picaud, S., Wells, C., et al. (2014). Dual kinase-bromodomain inhibitors for rationally designed polypharmacology. Nat Chem Biol 10, 305–312. 10.1038/nchembio.1471.

55. Ember, S.W., Zhu, J.Y., Olesen, S.H., Martin, M.P., Becker, A., Berndt, N., Georg, G.I., and Schonbrunn, E. (2014). Acetyl-lysine binding site of bromodomain-containing protein 4 (BRD4) interacts with diverse kinase inhibitors. ACS Chem Biol 9, 1160–1171. 10.1021/cb500072z.

56. Lin, A., Giuliano, C.J., Palladino, A., John, K.M., Abramowicz, C., Yuan, M.L., Sausville, E.L., Lukow, D.A., Liu, L., Chait, A.R., et al. (2019). Off-target toxicity is a common mechanism of action of cancer drugs undergoing clinical trials. Sci Transl Med 11. 10.1126/scitranslmed.aaw8412.

57. Klaeger, S., Heinzlmeir, S., Wilhelm, M., Polzer, H., Vick, B., Koenig, P.A., Reinecke, M., Ruprecht, B., Petzoldt, S., Meng, C., et al. (2017). The target landscape of clinical kinase drugs. Science 358. 10.1126/science.aan4368.

58. Hawley, S.A., Pan, D.A., Mustard, K.J., Ross, L., Bain, J., Edelman, A.M., Frenguelli, B.G., and Hardie, D.G. (2005). Calmodulin-dependent protein kinase kinase-beta is an alternative upstream kinase for AMP-activated protein kinase. Cell Metab 2, 9–19. 10.1016/j.cmet.2005.05.009.

59. Woods, A., Dickerson, K., Heath, R., Hong, S.P., Momcilovic, M., Johnstone, S.R., Carlson, M., and Carling, D. (2005). Ca2+/calmodulin-dependent protein kinase kinase-beta acts upstream of AMP-activated protein kinase in mammalian cells. Cell Metab 2, 21–33. 10.1016/j.cmet.2005.06.005.

60. Hurley, R.L., Anderson, K.A., Franzone, J.M., Kemp, B.E., Means, A.R., and Witters, L.A. (2005). The Ca2+/calmodulin-dependent protein kinase kinases are AMP-activated protein kinase kinases. J Biol Chem 280, 29060–29066. 10.1074/jbc.M503824200.

61. Tokumitsu, H., Inuzuka, H., Ishikawa, Y., Ikeda, M., Saji, I., and Kobayashi, R. (2002). STO-609, a specific inhibitor of the Ca(2+)/calmodulin-dependent protein kinase kinase. J Biol Chem 277, 15813–15818. 10.1074/jbc.M201075200.

62. Yu, Q., Liu, X., Keller, M.P., Navarrete-Perea, J., Zhang, T., Fu, S., Vaites, L.P., Shuken, S.R., Schmid, E., Keele, G.R., et al. (2023). Sample multiplexing-based targeted pathway proteomics with real-time analytics reveals the impact of genetic variation on protein expression. Nat Commun 14, 555. 10.1038/s41467-023-36269-7.

63. Erickson, B.K., Rose, C.M., Braun, C.R., Erickson, A.R., Knott, J., McAlister, G.C., Wuhr, M., Paulo, J.A., Everley, R.A., and Gygi, S.P. (2017). A Strategy to Combine Sample Multiplexing with Targeted Proteomics Assays for High-Throughput Protein Signature Characterization. Mol Cell 65, 361–370. 10.1016/j.molcel.2016.12.005.

64. Shuken, S.R., Yu, Q., and Gygi, S.P. (2024). Inserting Pre-analytical Chromatographic Priming Runs Significantly Improves Targeted Pathway Proteomics with Sample Multiplexing. J Proteome Res 23, 1834–1843. 10.1021/acs.jproteome.4c00096.

65. Shuken, S.R., Frere, G.A., Beard, C.R., McGann, C.D., Canterbury, J.D., Zuniga, N.R., Gassaway, B.M., Dawson, S.L., Ooi, K.H., Paulo, J.A., et al. (2026). Next-generation multiplexed targeted proteomics quantifies post-translational modifications in disease and compound-protein interactions with high throughput. Nat Commun 17. 10.1038/s41467-026-76929-y.

66. McAlister, G.C., Nusinow, D.P., Jedrychowski, M.P., Wühr, M., Huttlin, E.L., Erickson, B.K., Rad, R., Haas, W., and Gygi, S.P. (2014). MultiNotch MS3 enables accurate, sensitive, and multiplexed detection of differential expression across cancer cell line proteomes. Analytical Chemistry 86, 7150–7158. 10.1021/ac502040v.

67. Ting, L., Rad, R., Gygi, S.P., and Haas, W. (2011). MS3 eliminates ratio distortion in isobaric multiplexed quantitative proteomics. Nat Methods 8, 937–940. 10.1038/nmeth.1714.

68. Tsitsiridis, G., Steinkamp, R., Giurgiu, M., Brauner, B., Fobo, G., Frishman, G., Montrone, C., and Ruepp, A. (2023). CORUM: the comprehensive resource of mammalian protein complexes-2022. Nucleic Acids Res 51, D539–d545. 10.1093/nar/gkac1015.

69. Huttlin, E.L., Bruckner, R.J., Navarrete-Perea, J., Cannon, J.R., Baltier, K., Gebreab, F., Gygi, M.P., Thornock, A., Zarraga, G., Tam, S., et al. (2021). Dual proteome-scale networks reveal cell-specific remodeling of the human interactome. Cell 184, 3022– 3040.e3028. 10.1016/j.cell.2021.04.011.

70. Huttlin, E.L., Bruckner, R.J., Paulo, J.A., Cannon, J.R., Ting, L., Baltier, K., Colby, G., Gebreab, F., Gygi, M.P., Parzen, H., and, et al. (2017). Architecture of the human interactome defines protein communities and disease networks. Nature 545, 505–509. 10.1038/nature22366.

71. Mirdita, M., Schütze, K., Moriwaki, Y., Heo, L., Ovchinnikov, S., and Steinegger, M. (2022). ColabFold: making protein folding accessible to all. Nat Methods 19, 679–682. 10.1038/s41592-022-01488-1.

72. Evans, R., O’Neill, M., Pritzel, A., Antropova, N., Senior, A., Green, T., Žídek, A., Bates, R., Blackwell, S., Yim, J., et al. (2022). Protein complex prediction with AlphaFold-Multimer. bioRxiv, 2021.10.04.463034.

73. Savitski, M.M., Mathieson, T., Zinn, N., Sweetman, G., Doce, C., Becher, I., Pachl, F., Kuster, B., and Bantscheff, M. (2013). Measuring and managing ratio compression for accurate iTRAQ/TMT quantification. J Proteome Res 12, 3586–3598. 10.1021/pr400098r.

74. Lin, A., Giuliano, C.J., Sayles, N.M., and Sheltzer, J.M. (2017). CRISPR/Cas9 mutagenesis invalidates a putative cancer dependency targeted in on-going clinical trials. Elife 6. 10.7554/eLife.24179.

75. Huang, H.T., Seo, H.S., Zhang, T., Wang, Y., Jiang, B., Li, Q., Buckley, D.L., Nabet, B., Roberts, J.M., Paulk, J., et al. (2017). MELK is not necessary for the proliferation of basal-like breast cancer cells. Elife 6. 10.7554/eLife.26693.

76. Giuliano, C.J., Lin, A., Smith, J.C., Palladino, A.C., and Sheltzer, J.M. (2018). MELK expression correlates with tumor mitotic activity but is not required for cancer growth. Elife 7. 10.7554/eLife.32838.

77. Julian, L., Crozier, L., Lukow, D., Swamy, A., Mishra, S., Hagenson, R.A., Sennhenn, P., Sausville, E.L., McGeoch, A.J.S., Thompson, S.L., et al. (2026). A genetic platform to deconvolve efficacy and toxicity reveals the on-target effects of CDK11 inhibition in vivo. Nat Commun 17. 10.1038/s41467-026-78814-0.

78. Zhang, X., Vadas, O., Perisic, O., Anderson, K.E., Clark, J., Hawkins, P.T., Stephens, L.R., and Williams, R.L. (2011). Structure of lipid kinase p110beta/p85beta elucidates an unusual SH2-domain-mediated inhibitory mechanism. Mol Cell 41, 567–578. 10.1016/j.molcel.2011.01.026.

79. Liu, X., Yang, S., Hart, J.R., Xu, Y., Zou, X., Zhang, H., Zhou, Q., Xia, T., Zhang, Y., Yang, D., et al. (2021). Cryo-EM structures of PI3Kalpha reveal conformational changes during inhibition and activation. Proc Natl Acad Sci U S A 118. 10.1073/pnas.2109327118.

80. Hughes, C.S., Foehr, S., Garfield, D.A., Furlong, E.E., Steinmetz, L.M., and Krijgsveld, J. (2014). Ultrasensitive proteome analysis using paramagnetic bead technology. Molecular Systems Biology 10, MSB145625. 10.15252/msb.20145625.

81. Hughes, C.S., Moggridge, S., Müller, T., Sorensen, P.H., Morin, G.B., and Krijgsveld, J. (2019). Single-pot, solid-phase-enhanced sample preparation for proteomics experiments. Nat Protoc 14, 68–85. 10.1038/s41596-018-0082-x.

82. Rad, R., Li, J., Mintseris, J., O’Connell, J., Gygi, S.P., and Schweppe, D.K. (2021). Improved Monoisotopic Mass Estimation for Deeper Proteome Coverage. J Proteome Res 20, 591–598. 10.1021/acs.jproteome.0c00563.

83. Elias, J.E., and Gygi, S.P. (2007). Target-decoy search strategy for increased confidence in large-scale protein identifications by mass spectrometry. Nat Methods 4, 207–214. 10.1038/nmeth1019.

84. Eng, J.K., Jahan, T.A., and Hoopmann, M.R. (2013). Comet: an open-source MS/MS sequence database search tool. Proteomics 13, 22–24. 10.1002/pmic.201200439.

85. Huttlin, E.L., Jedrychowski, M.P., Elias, J.E., Goswami, T., Rad, R., Beausoleil, S.A., Villén, J., Haas, W., Sowa, M.E., and Gygi, S.P. (2010). A tissue-specific atlas of mouse protein phosphorylation and expression. Cell 143, 1174–1189. 10.1016/j.cell.2010.12.001.

86. Savitski, M.M., Wilhelm, M., Hahne, H., Kuster, B., and Bantscheff, M. (2015). A Scalable Approach for Protein False Discovery Rate Estimation in Large Proteomic Data Sets. Mol Cell Proteomics 14, 2394–2404. 10.1074/mcp.M114.046995.

87. Tyanova, S., Temu, T., Sinitcyn, P., Carlson, A., Hein, M.Y., Geiger, T., Mann, M., and Cox, J. (2016). The Perseus computational platform for comprehensive analysis of (prote)omics data. Nature Methods 13, 731–740. 10.1038/nmeth.3901.

88. Pettersen, E.F., Goddard, T.D., Huang, C.C., Meng, E.C., Couch, G.S., Croll, T.I., Morris, J.H., and Ferrin, T.E. (2021). UCSF ChimeraX: Structure visualization for researchers, educators, and developers. Protein Sci 30, 70–82. 10.1002/pro.3943.

89. Jumper, J., Evans, R., Pritzel, A., Green, T., Figurnov, M., Ronneberger, O., Tunyasuvunakool, K., Bates, R., Zidek, A., Potapenko, A., et al. (2021). Highly accurate protein structure prediction with AlphaFold. Nature 596, 583–589. 10.1038/s41586-021-03819-2.

90. Szklarczyk, D., Kirsch, R., Koutrouli, M., Nastou, K., Mehryary, F., Hachilif, R., Gable, A.L., Fang, T., Doncheva, N.T., Pyysalo, S., et al. (2023). The STRING database in 2023: protein-protein association networks and functional enrichment analyses for any sequenced genome of interest. Nucleic Acids Res 51, D638–d646. 10.1093/nar/gkac1000.

